# Tracking Shortlist Stability in Mass Spectra of Rat Brain Extracts to Guide Semi-High-Throughput Protein Screening

**DOI:** 10.64898/2026.12.20.775622

**Authors:** Brayden Storey, Jacob Williams, Yingjie Wang, Zhiying Shan, Lanrong Bi

**Affiliations:** Department of Chemistry, Michigan Technological University, 1400 Townsend Drive, Houghton, Michigan 49931, United States; School of Health, Human, and Biological Systems, Michigan Technological University, 1400 Townsend Drive, Houghton, Michigan 49931, United States; Health Research Institute, Michigan Technological University, 1400 Townsend Drive, Houghton, Michigan 49931, United States

**Keywords:** MALDI-TOF MS, brain extracts, baseline correction, peak integration, feature selection

## Abstract

Spectral processing can change which feature ranks first without changing the two candidates selected for protein identification. We tested both decisions in four archived matrix-assisted laser desorption/ionization time-of-flight (MALDI-TOF) mass spectra of brain extracts from healthy rats. At each urea concentration (0 and 2 M), we compared one spectrum after C18 cleanup with one after C4 cleanup. We ranked six retrospectively selected mass windows by decreasing C18/C4 signal ratio under 27 processing settings per pair. Background subtraction changed first place in 46 of 54 rankings. It changed the two-feature shortlist at every setting for the 0 M pair and at none for the 2 M pair. Switching from adjusted height to integrated area changed first place in 12 rankings. In each case, the top two features exchanged places, with the leading area ratio exceeding the second by 0.23-16.42%. Differences in effective width accounted for all seven exchanges at 2 M. The only replacement after integration occurred when *m/z* 5,900 rose from fourth to second while *m/z* 8,519 remained first. These results support reranking all eligible windows and reporting the margin between the last selected and first excluded features. For semi-high-throughput protein screening, automated checks could flag unstable shortlists for review. In neuropathology, such shortlists could guide protein identification in scarce regional extracts and localization of confirmed proteins relative to lesions in adjacent sections.

## 1. Introduction

A laboratory screening scarce tissue may have enough material to identify only one or two spectral features. The distinction matters when two processing methods give different rankings. An exchange between first and second place redirects the search for a single candidate but preserves a two-feature shortlist. A change in second place can alter that shortlist even if both methods agree on the leading feature.

In tissue sections, matrix-assisted laser desorption/ionization time-of-flight mass spectrometry (MALDI-TOF MS) can link candidate signals to anatomical structures.^1,2^ In rat brain, for example, the localization of signals to myelinated regions led Nicklay and colleagues to investigate myelin proteolipid protein and its splice variant DM-20.^2^ Homogenizing a dissected region removes this spatial information. Several tissue compartments can then contribute ions to the same mass-to-charge (*m/z*) interval in the extract.

For bulk extracts, one way to prioritize features is to compare their responses after C18 and C4 reversed-phase cleanup. Differences in ion suppression and analyte incorporation into matrix crystals can affect the C18/C4 signal ratio, so the ratio alone cannot establish analyte recovery.^3,4^ A ratio above unity indicates a larger C18 signal, but even the highest ratio can fall below unity. A feature can therefore rank first under two processing conditions while favoring opposite preparations.

Baseline subtraction and normalization influence contrast in MALDI imaging.^5,6^ Gonçalves and colleagues found that selecting features across the mass range improved interlaboratory reproducibility relative to selection by intensity alone.^7^ Picaud and colleagues jointly estimated the baseline and deconvolved peaks in linear MALDI-TOF spectra.^8^ Overlapping isotope clusters complicate peptide quantification by height or area.^9^ In an immunoaffinity MALDI assay, agreement among estimates based on peak intensity, area and signal-to-noise ratio (S/N) varied with analyte and acquisition mode.^10^ In a study of surface-enhanced laser desorption/ionization spectra, Zou and colleagues traced discrepancies between biomarker lists partly to differences in which peaks the algorithms detected.^11^ A separate question arises when the same features remain eligible throughout. How often does processing change the candidates selected for follow-up, and how often does it simply reorder them?

Background subtraction and integration can affect a ranking through different properties of the signal. A larger local background can account for an apparent height advantage in one spectrum. Integration also incorporates effective width, defined as area divided by adjusted height. The C18/C4 area ratio equals the adjusted height ratio multiplied by the effective width ratio. A width difference can therefore reverse the order of two features ranked by adjusted height.

We examined these decisions in four archived MALDI-TOF spectra of rat brain extracts. For each C18/C4 pair, we kept the same six candidate windows in the ranking across all 27 processing settings. We tracked which preparation gave the larger response, which feature ranked first and which two features would advance together. We then quantified the change in the competing ratios needed to tie first with second or second with third. These margins identify the comparisons for which independent estimates of repeatability matter most.

## 2. Materials and Methods

### 2.1. Study design and selection of archived spectra

We reanalyzed archived positive-ion linear MALDI-TOF spectra of brain extracts from healthy Sprague-Dawley rats. Each of the four primary spectra represented one combination of C4 or C18 ZipTip cleanup and 0 or 2 M urea. Each was labeled as a 20-shot acquisition (Figure 1 and Table S1). An institutional animal care and use committee approved the protocols for the original tissue collection. This reanalysis involved no additional animal procedures.

Variable elution prompted repeat cleanups or replicate spotting of some extracts. When repeats were available, we compared peak intensities, baseline noise and peak diversity by eye. We retained one spectrum with a smooth baseline and a pattern judged representative. The archive did not link alternative spectra or counts of attempted acquisitions to the retained profiles.

For each measure, six windows in four spectra yielded 24 values and 12 C18/C4 ratios per setting. We ranked the six ratios at each urea concentration separately. The same C4 and C18 spectra formed a pair at all 27 settings. Pairing by condition does not establish animal matching. We performed no animal-level tests.

### 2.2. Matrix formulations, acquisition and profile exports

We mixed acetonitrile and aqueous 0.1% trifluoroacetic acid (30:70, v/v) to prepare TA30. We prepared saturated solutions of sinapinic acid in ethanol (SA1) and TA30 (SA2) and of super-DHB (sDHB) in TA30. The preparation records document matrix trials but do not specify the matrix or batch for each primary spectrum (Supporting Information, p S-2).

We used a Bruker microflex with flexControl 3.4.135.0. Representative settings included source voltages of 20.00 and 17.85 kV, lens and detector voltages of 9.00 and 3.06 kV, respectively, a 450 ns pulsed extraction delay and a 0.5 ns sampling interval. The typical lower-range laser repetition rate was 7.5 Hz. We used instrument-reported shot counts for sums (e.g., 240 for C18 in record S4).

We used the exported grids without resampling, additional smoothing or global normalization. The lower-range export (LP_Bi_TDP_5k-20kDa, spectra.csv) comprised 92,155 points over *m/z* 3,800.080–20,999.916. Higher-range spectra (LP_Bi_TDP_20k-60kDa, 120,787 points over *m/z* 18,999.932–60,999.262) and controls served only for qualitative comparisons (Figures S1–S3).

### 2.3. Regional spectra and within-spectrum rankings

We counted each distinct record once (Supporting Information, archive index). For four SD3 hippocampal intervals, we subtracted the nominal *m/z* from each instrument-reported centroid and calculated signed (S12 − S11) and absolute differences between acquisitions (Table 2). Positions read from plots were approximate.

We calculated intensity and instrument S/N ratios for 200-shot SD2 C1 cortical spectra (5 µL/2.5 µL and ES10/ES50) and plotted their base-2 logarithms (Table 3). We also divided the intensity near *m/z* 6,200 by that near 8,500 at each volume. Volume labels do not establish protein load.

In three hippocampal exports and one cortical sum, we ranked positive signals within each trace for each measure and setting (Table 4). We used five shared windows because the SD3 trace began above *m/z* 4,900. We also examined six windows in cortex and repeated the five-window analysis for settings with positive adjusted maxima in all five windows (Table S10).

### 2.4. Mass windows and local background estimation

We retrospectively selected windows centered at *m/z* 4,900, 5,900, 7,480, 8,519, 9,940 and 15,840 with respective half-widths of 40, 50, 45, 50, 60 and 85 *m/z* units. At each urea concentration, *k* indexes the window, *c* the sorbent and *m* the *m/z* coordinate. We included all samples within or on the boundaries of W*_k_*. Each adjacent flank included its outer limit and excluded the window boundary.

Each primary flank spanned 35 *m/z* units. We paired its median coordinate *m̃* with its 20th-percentile intensity *q*, using linear interpolation for quantiles. The line through the left (L) and right (R) points defined the local background *b_kc_*(*m*) for each trace.

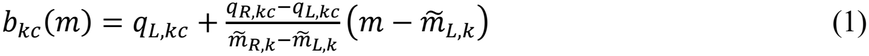

### 2.5. Recorded height, adjusted height and integrated area

Let *y_ic_* denote the intensity at *m_i_*. We took the maximum recorded intensity as *H* and the maximum pointwise residual as *H*^∗^, both in arbitrary units (a.u.). We located the two apices independently and used the lowest *m/z* for tied maxima.

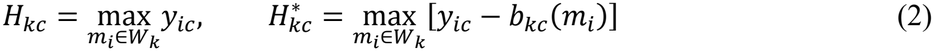

We set negative residuals to zero before trapezoidal integration over the *n_k_* samples in ascending order. We used the measured spacing *m_i_*_+1_ − *m_i_* without interpolating to the window boundaries. Area *A* has units of a.u. × *m/z*.

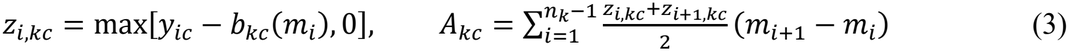

At *m/z* 8,519 and 2 M urea, we calculated the uniform decrease in C18 background required to equalize the two primary areas (Figure 2D). Because all residuals were positive, we divided the area difference (C4 minus C18) by the span between the first and last sampled coordinates (eq 3).

### 2.5. C18/C4 ratios, effective width and signal reversals

For each measure X (recorded height, adjusted height or area), we calculated the C18/C4 ratio and its base-2 logarithm. A ratio *R* > 1 indicates a larger C18 response. For windows *k* and *j*, *D_kj_* compares the two area ratios on the log₂ scale.

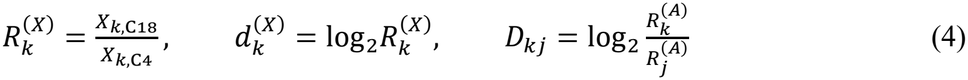

For *H*^∗^ > 0, effective width *E* is the width in *m/z* units of a rectangle with height *H*^∗^ and area *A*. The area ratio equals the product of the adjusted height and effective width ratios (eq 5). We calculated percentage differences relative to C4 as 100(*R* − 1).

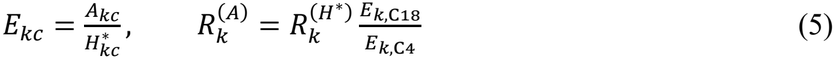

We defined *Δ* as C18 minus C4 and *B_kc_* as the background at the recorded apex. Equation 6 applies only when both apices retain their positions after subtraction. We scored a height reversal when the recorded and adjusted differences had opposite signs, using eq 2 even if either apex moved.

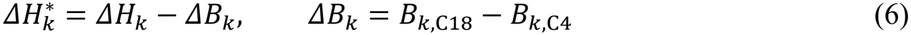

### 2.6. Processing settings and window placement

With centers fixed, we varied all six half-widths by the same offset (−10, 0 or +10 *m/z* units). We combined each offset with three flank widths (25, 35, 45 *m/z* units) and three percentiles (10th, 20th, 50th). We numbered the 27 settings with percentile varying fastest and offset slowest (Figure 3). The primary setting (14) used zero offset, 35-unit flanks and the 20th percentile.

We compared widths at fixed flank width and percentile (Figure 4). Separately, we recentered each window once on its adjusted apex *a_kc_* in each trace, retaining its half-width ℎ*_k_* at that setting (eq 7).

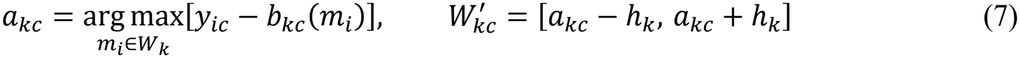

We integrated over the shifted limits using the original background line, then moved both flanks, refitted the line and reintegrated (eqs 1–3). We compared ratios and leaders at successive steps and between the initial and final windows (Tables S3 and S7).

For the SD1 hippocampal spectrum, we repeated the *m/z* 15,840/8,519 area comparison with equal half-widths of 50 or 85 *m/z* units. This post hoc check used all nine combinations of flank width and percentile before and after refitting (Table S10C).

### 2.7. Direction of the C18/C4 response

We indexed settings by *s*. The indicator **I**[*P*] equals 1 if *P* holds and 0 otherwise. For fixed and recentered windows separately, we recorded the range of area ratios and counted settings with larger C18 areas.

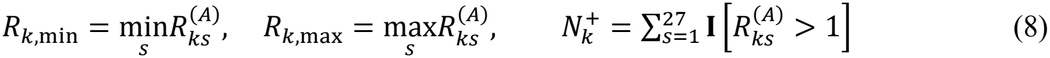

For each fixed window, we assessed agreement across the three measures X and 27 settings. Agreement (*C_k_* = 1) required all 81 ratios to lie strictly on the same side of 1. We summed *C_k_* over six windows at each urea concentration and combined the counts.

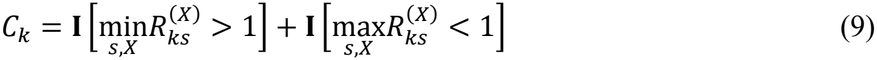

### 2.8. First-place changes and two-feature shortlist membership

At each setting and urea concentration, we ranked the six unrounded C18/C4 ratios in descending order for each measure. The largest ratio ranked first even if all six were below 1. No ratios tied. For each window, 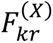 counts the settings in which it occupied rank *r* (Figure S4).

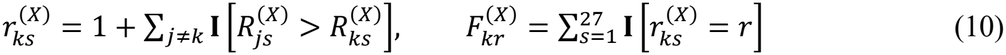

For measures X and *Y*, we paired rankings at the same setting and urea concentration. We compared recorded with adjusted height for background correction and adjusted height with fixed-window area for integration. In eq 11, *L* identifies the leader and *T* counts changes in first place per concentration.

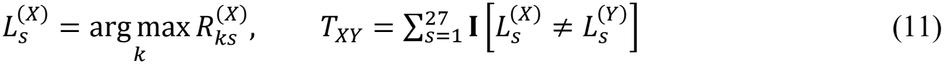

We scored changes in first place and shortlist membership separately for each step across 54 rankings (27 per concentration). Exchanging ranks 1 and 2 preserved the shortlist. Replacing either member changed it. For each window, Table 1B counts crossings of 1, changes in rank and entries into or exits from first place.

### 2.9. Margins and sensitivity of the leading ranks

For the two largest ratios in each ranking, *R₁* and *R₂*, the absolute margin was *R₁* − *R₂* and the relative margin in percent was 100(*R₁*− *R₂*)/*R₂*. We summarized the relative area margins for settings in which integration changed first place (Table S4).

For adjacent ratios *a* > *b*, we decreased *a* and increased *b* by the same percentage, holding all other ratios fixed. The percentage required for a tie is 100(*a* − *b*)/(*a* + *b*). We evaluated ranks 1–2 for a single candidate and ranks 2–3 for the shortlist. We reported median thresholds over 54 rankings separately for adjusted height and area.

### 2.10. Local signal-to-noise estimate

The primary profiles lacked linked instrument S/N values. At setting 14 we fitted separate least-squares lines to the two flanks and pooled their residuals. We divided adjusted height by 1.4826 times the median absolute deviation about the pooled median. This local S/N proxy includes spectral structure. We calculated the Pearson correlation between consecutive residuals within each flank and reported the median across 48 flanks (Table S5).

### 2.11. Alternative background models

We compared five baseline configurations at the nominal window widths. Two used 35-unit flanks with either the primary percentile line or an unweighted least-squares fit to both flanks. A third used a white top-hat filter with a radius of 120 *m/z* units. A running minimum followed by a running maximum estimated the background. We separately tested radii of 96 and 144 *m/z* units (Table S6).

We implemented two MALDIquant 1.22.3 options in Python and checked them against published examples.^12^ Statistics-sensitive nonlinear iterative peak clipping (SNIP) used decreasing offsets from 100 samples to 1. TopHat used a radius of 100 samples. Both operated on full traces before measurement by eqs 2 and 3 (Table S8 and Software_baselines.md).

### 2.12. Random window placement

Using NumPy PCG64 (seed 20261219), we drew six centers independently from continuous uniform distributions in Table 1A order. For each draw we reduced the common *m/z* range at both ends by the nominal half-width plus 35 units. We rejected entire sets if windows including their flanks touched or overlapped. We applied 10,000 accepted sets to all four traces using 35-unit flanks and the 20th percentile.

We counted height reversals in sets with positive adjusted maxima in both spectra for all 12 comparisons (Figure 5B). Ties counted as nonreversals. We stratified comparisons post hoc by whether the recorded maximum exceeded both flank maxima in each trace (Table S9).

### 2.13. Reference ion masses

We modeled 13 forms of eight rat proteins from UniProtKB sequences.^13,14^ To the sum of average residue masses, we added water (18.01528 Da) and 42.0367 Da per acetyl group (Table S11). We added 1.007276 Da per proton and divided by charge (1 or 2). We compared each calculated *m/z* with all three window widths, the range of the four adjusted apices at setting 14 and the nearest individual apex.

## 3. Results

### 3.1. Background correction changed the shortlist at every setting for the 0 M pair

We ranked six windows by decreasing C18/C4 signal ratio under 27 settings for each pair of spectra (Figure 1A–D). Background subtraction changed the leading feature in 46 of 54 rankings and the two-feature shortlist in 27. Integration changed the leader in 12 and the shortlist in one (Table 1, Figure S4 and Supporting Information, p S-1).

The recorded height rankings were identical across settings within each pair. At 0 M urea, subtraction moved *m/z* 7,480 into the pair in place of 5,900 at every setting and ahead of 4,900 in 20. At 2 M, subtraction always retained *m/z* 4,900 and 8,519 but moved 4,900 ahead of 8,519 in 26 settings.

**Figure 1.**
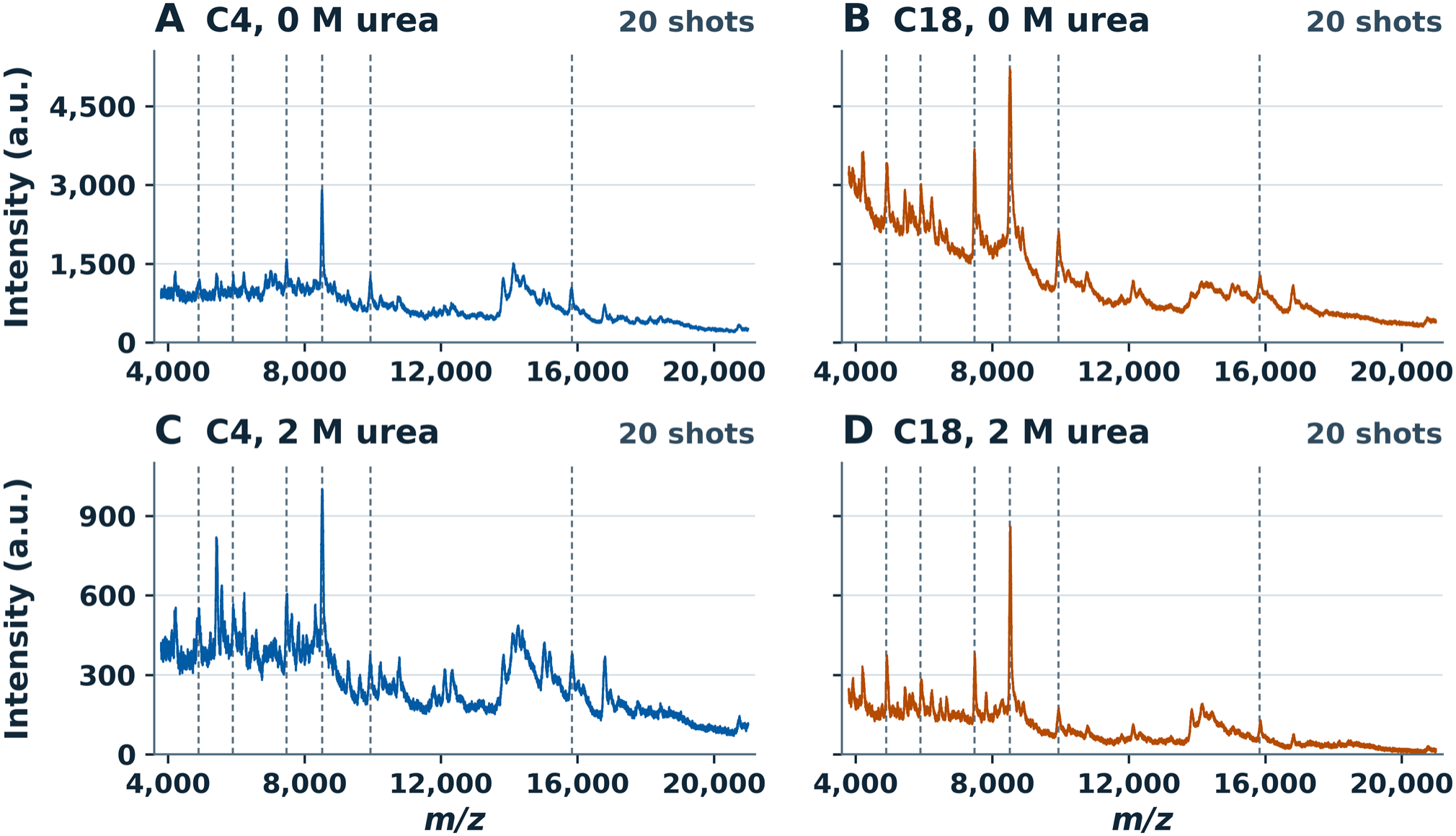
MALDI-TOF mass spectra of rat brain extracts after C4 and C18 ZipTip cleanup at two urea concentrations. **(A, B)** C4 (blue) and C18 (orange) profiles at 0 M urea. **(C, D)** Corresponding profiles at 2 M urea. Each trace shows one retained positive-ion linear acquisition labeled as 20 laser shots, plotted before local background correction and without additional smoothing or normalization. Vertical dashed lines mark the centers of the six windows selected for analysis at *m/z* 4,900, 5,900, 7,480, 8,519, 9,940 and 15,840. Recorded peak heights were greater in C18 at all six windows at 0 M and in C4 at all six windows at 2 M. Intensity is expressed in arbitrary units (a.u.). The two profiles in each row share an intensity scale. The scales differ between rows.

Recorded height, adjusted height and area favored the same preparation at every setting in 9 of 12 comparisons (six windows at each urea concentration, Table 1A). In the other three, subtraction consistently reversed the height contrast. At 0 M, *m/z* 15,840 switched from a larger C18 peak to a larger C4 peak yet remained last. At 2 M, both leading windows switched from C4 to C18 by height. C18 gave the larger area in 20 of 27 settings at *m/z* 4,900 and 12 of 27 at *m/z* 8,519.

### 3.2. Peak height and local S/N favored different preparations in three comparisons

The local S/N proxy ranged from 9.48 to 67.66 across 24 primary measurements. In 3 of 12 comparisons, the taller adjusted peak had the lower local S/N. At *m/z* 8,519 and 0 M, the C18 peak was 1.58 times as tall as the C4 peak, but its flanks varied more and its local S/N was lower (44.36 vs 52.45, Table S5).

**Table 1.** C18/C4 signal ratios and changes in direction and rank across six mass windows.

| **A. Preparation and window** |  | **Primary C18/C4 ratios** |  |  | **All 27 fixed-window settings** |  |  |
| **Urea (M)** | **Center ± half-width (*m/z*)** | **Recorded height** | **Adjusted height** | **Adjusted area** | **Area ratio range** | **Area ratio > 1 (settings)** |  |
|---|---|---|---|---|---|---|---|
| 0 | 4,900 ± 40 | 2.838 | 3.111 | 3.315 | 2.655–4.695 | 27/27 |  |
| 0 | 5,900 ± 50 | 2.346 | 2.063 | 2.452 | 2.237–2.883 | 27/27 |  |
| 0 | 7,480 ± 45 | 2.322 | 3.269 | 3.542 | 3.160–4.037 | 27/27 |  |
| 0 | 8,519 ± 50 | 1.797 | 1.576 | 1.762 | 1.639–1.852 | 27/27 |  |
| 0 | 9,940 ± 60 | 1.663 | 1.385 | 1.653 | 1.488–1.713 | 27/27 |  |
| 0 | **15,840 ± 85** | **1.213** | **0.821** | 0.854 | 0.806–0.889 | 0/27 |  |
| 2 | **4,900 ± 40** | **0.679** | **1.338** | 1.162 | 0.856–2.205 | 20/27 |  |
| 2 | 5,900 ± 50 | 0.499 | 0.729 | 0.820 | 0.698–0.885 | 0/27 |  |
| 2 | 7,480 ± 45 | 0.629 | 0.948 | 0.785 | 0.753–0.813 | 0/27 |  |
| 2 | **8,519 ± 50** | **0.859** | **1.122** | 0.997 | 0.956–1.045 | 12/27 |  |
| 2 | 9,940 ± 60 | 0.467 | 0.602 | 0.639 | 0.562–0.648 | 0/27 |  |
| 2 | 15,840 ± 85 | 0.338 | 0.453 | 0.351 | 0.321–0.352 | 0/27 |  |
| **B. Changes in signal direction, rank and first place** |  |  |  |  |  |  |  |
| **Comparison** |  | **Recorded → adjusted height** |  |  | **Adjusted height → area** |  |  |
| **Urea (M)** | ***m/z*** | **Direction** | **Rank** | **First place** | **Direction** | **Rank** | **First place** |
| 0 | 4,900 | 0 | **20** | **20** | 0 | **5** | **5** |
| 0 | 5,900 | 0 | **27** | 0 | 0 | 0 | 0 |
| 0 | 7,480 | 0 | **27** | **20** | 0 | **5** | **5** |
| 0 | 8,519 | 0 | 0 | 0 | 0 | 0 | 0 |
| 0 | 9,940 | 0 | 0 | 0 | 0 | 0 | 0 |
| 0 | 15,840 | **27** | 0 | 0 | 0 | 0 | 0 |
| 2 | 4,900 | **27** | **26** | **26** | **7** | **8** | **7** |
| 2 | 5,900 | 0 | 0 | 0 | 0 | **20** | 0 |
| 2 | 7,480 | 0 | 0 | 0 | 0 | **20** | 0 |
| 2 | 8,519 | **27** | **26** | **26** | **15** | **7** | **7** |
| 2 | 9,940 | 0 | 0 | 0 | 0 | 0 | 0 |
| 2 | 15,840 | 0 | 0 | 0 | 0 | 0 | 0 |

**A. Response ratios.** Ratios above 1 favor C18 and those below 1 favor C4. Bold height ratios mark reversals after subtraction. The primary setting used the listed half-widths, 35-unit flanks and the 20th percentile. The last two columns give the range of fixed-window area ratios and the number of settings with a larger C18 area. The Supporting Information gives absolute areas and a worked example.
**B. Counts per window across 27 matched settings.** Direction counts crossings of 1, rank counts any change among six positions, and first place counts entries into or exits from rank 1. Each change of leader affects two rows. At 0 M, the two counts of 20 under first place describe the same 20 shifts from *m/z* 4,900 to 7,480 after correction. The ratio at 7,480 stayed above 1 throughout. At 15,840, the ratio crossed 1 in all 27 settings without changing rank. The shortlist comprises the first two windows in either order (Figure S4).

### 3.3. Background and effective width accounted for reversals in the C18/C4 contrast

At *m/z* 15,840 and 0 M urea, the difference in fitted background between the C18 and C4 apices (302.6 a.u.) exceeded the difference in recorded height (223.0 a.u.). Subtraction lowered the C18/C4 height ratio from 1.213 to 0.821 (Figure 2A,B). The primary area ratio was 0.854. C4 gave the larger area at this mass in all fixed and recentered windows.

The primary area ratio at *m/z* 7,480 was 4.15 times that at 15,840 (3.66–4.88 across matched settings). The two leading ratios were much closer. At the primary setting, *m/z* 7,480 led 4,900 by only 6.8% (3.542 vs 3.315, Figure 2C).

At *m/z* 8,519 and 2 M, subtraction raised the height ratio from 0.859 to 1.122, yet the area ratio was 0.997 (Figure 2D). Effective width equals integrated area (a.u. × *m/z*) divided by adjusted height (a.u.). The 12.2% greater adjusted height in C18 nearly offset its 11.2% smaller effective width (55.25 vs 62.21 *m/z* units), leaving the C18 area 0.32% smaller (eq 5).

Subtraction shifted the apex in 5 of 24 measurements at setting 14. Evaluating the residual only at the recorded apex would have underestimated the adjusted height in all five (Supporting Information, p S-13).

**Figure 2.**
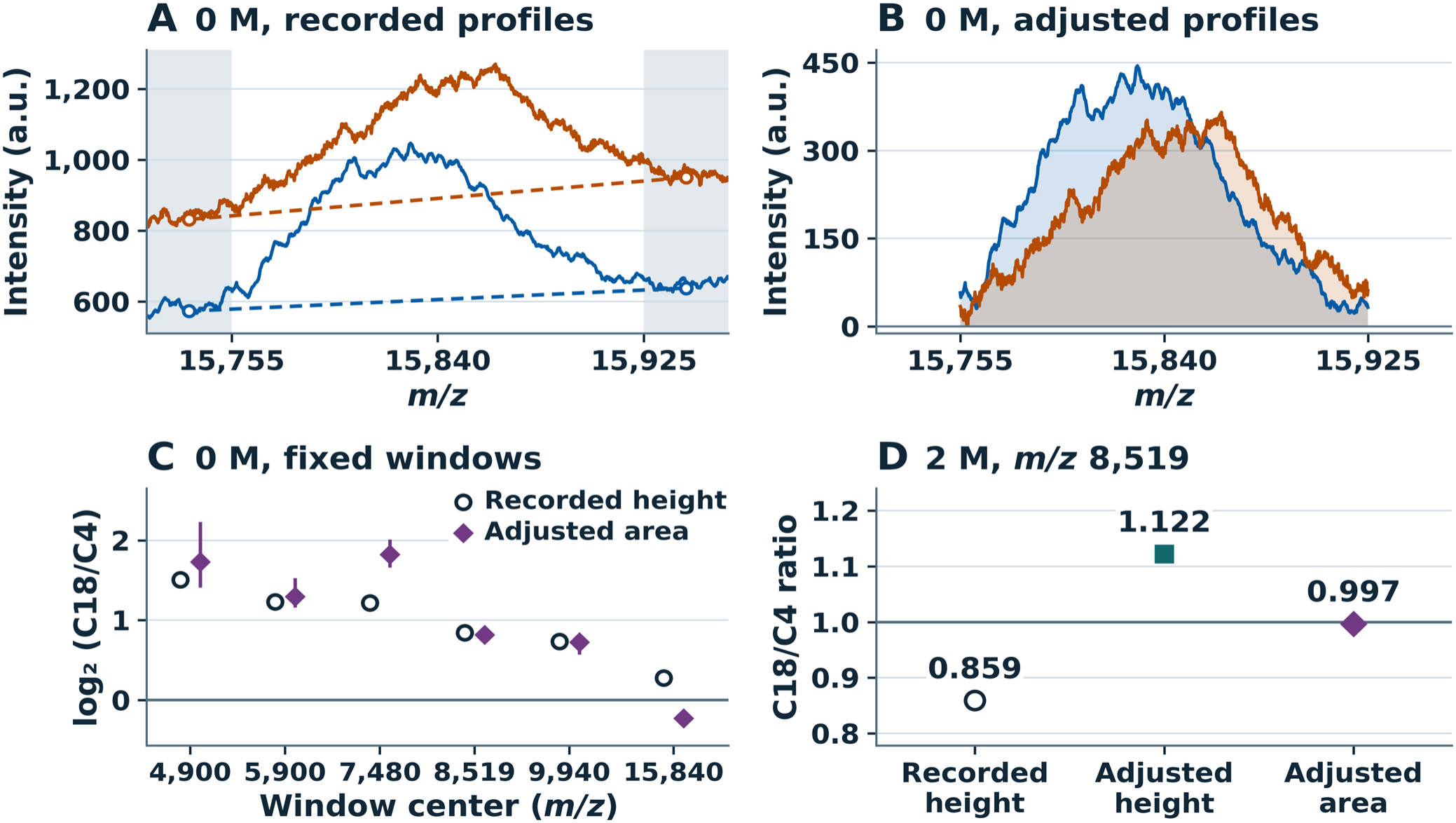
Effects of local background correction and peak integration on MALDI-TOF feature rankings in rat brain extracts. **(A)** Recorded C4 (blue) and C18 (orange) signals near *m/z* 15,840 at 0 M urea. Gray shading marks the two 35-unit flanks. Open circles show the 20th-percentile intensity at the median *m/z* of each flank. Dashed lines connect these estimates to define the local backgrounds. **(B)** Background-adjusted profiles. Shading under each curve shows the positive residuals integrated within the nominal *m/z* 15,755–15,925 window. Subtraction reversed the C18/C4 peak-height ratio from 1.213 to 0.821. The area ratio was 0.854. Intensities are in arbitrary units (a.u.). **(C)** Log₂ C18/C4 ratios for recorded height (open circles) and adjusted area (purple diamonds) at the primary setting across six fixed windows at 0 M. Vertical lines span the range of area ratios over 27 processing settings. **(D)** At *m/z* 8,519 and 2 M, the ratios were 0.859 for recorded height (open circle), 1.122 for adjusted height (teal square) and 0.997 for adjusted area (purple diamond). The smaller effective width in C18 nearly offset its greater adjusted height. Equal responses correspond to 0 in C and 1 in D.

### 3.4. All 12 changes in first place after integration preserved the leading pair

Integration moved *m/z* 4,900 ahead of 7,480 in 5 of 27 settings at 0 M urea (Figure 3A) and 8,519 ahead of 4,900 in 7 of 27 at 2 M (Figure 3B). The sole replacement occurred at a different setting (2 M, setting 25). The feature at *m/z* 5,900 rose from fourth to second, passing 7,480 and 4,900 while 8,519 remained first (Figure S4B).

**Figure 3.**
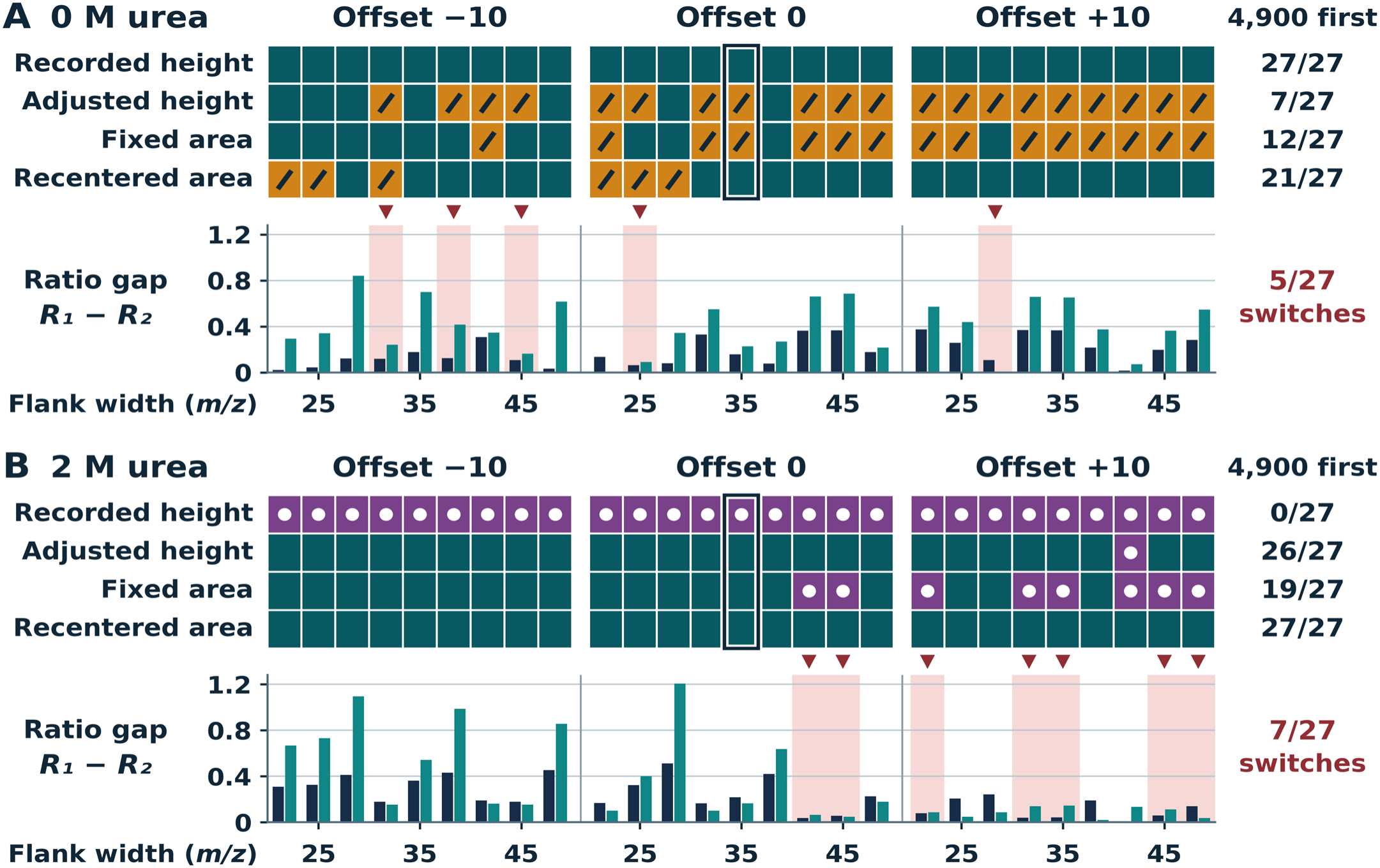
Changes in the leading MALDI-TOF feature and the margin over the runner-up. Columns show 27 settings for the same pair of rat brain spectra at **(A)** 0 M and **(B)** 2 M urea. Each cell identifies the largest C18/C4 ratio among six windows. Plain teal denotes *m/z* 4,900, orange with a diagonal stroke 7,480 and purple with a white dot 8,519. Rows show recorded height, adjusted height and adjusted area in fixed or recentered windows. Recentering moves each window to its adjusted apex and refits the background. Counts at right give first-place finishes for *m/z* 4,900. Each half-width offset (−10, 0 or +10 *m/z* units) includes 25-, 35- and 45-unit flanks, each at the 10th, 20th and 50th percentiles from left to right. The outline marks the primary setting (14). Paired bars give the absolute gap between the two largest ratios (*R₁* − *R₂*) for adjusted height (left, navy) and fixed-window area (right, teal). Red triangles and pink shading mark settings in which integration changed first place (5/27 at 0 M and 7/27 at 2 M).

In the seven exchanges at 2 M, the effective width in C18 was 19.0-25.7% smaller than in C4 at *m/z* 4,900 and only 9.4-11.0% smaller at 8,519. The larger width ratio at 8,519 outweighed the larger adjusted height ratio at 4,900 in every exchange (eq 5 and Table S4).

Across the 12 exchanges, the leading area ratio exceeded the runner-up by 0.23-16.42% (Table S4). Across all 54 rankings, the median opposing change required to tie first and second was 4.71% by adjusted height and 6.98% by area. The corresponding thresholds for second and third were 12.67% and 10.60%.

### 3.5. Wider windows had opposite effects on area ratios at *m/z* 4,900 and 8,519

At 2 M urea, the widest window gave a lower C18/C4 area ratio than the narrowest at *m/z* 4,900 and a higher ratio at *m/z* 8,519 in all nine matched comparisons (Figure 4A-D). Both ratios exceeded 1 in 5 of 27 fixed-window settings and in all 27 after recentering and refitting the background (Table S3).

**Figure 4.**
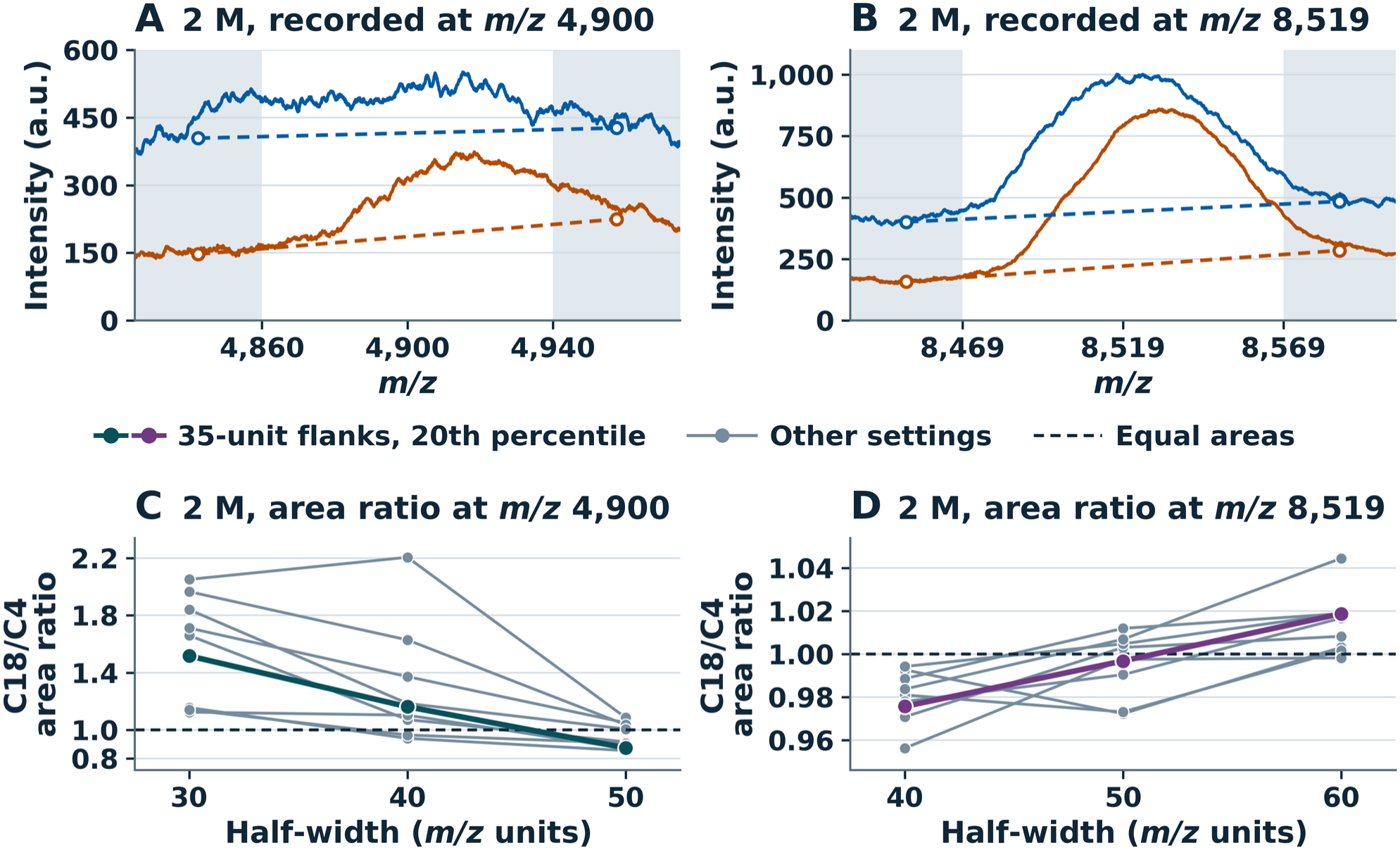
Opposing effects of integration window width on C18/C4 area ratios at *m/z* 4,900 and 8,519 in rat brain extracts prepared with 2 M urea. **(A, B)** Recorded C4 (blue) and C18 (orange) profiles in arbitrary units (a.u.). The primary windows span *m/z* 4,860–4,940 in A and 8,469–8,569 in B. Gray shading marks the flanks. Open circles show the 20th-percentile intensity at each flank’s median *m/z*. Dashed lines connect these estimates to define the local backgrounds. **(C, D)** Ratios of integrated positive residual areas as the window half-width changes at *m/z* 4,900 (C) and 8,519 (D). Each line holds the flank width and percentile constant. Teal and purple lines indicate 35-unit flanks and the 20th percentile. Gray lines represent the other eight combinations of flank width (25, 35 or 45 *m/z* units) and percentile (10th, 20th or 50th). Horizontal dashed lines mark equal areas. Across all nine matched comparisons, the widest window yielded a lower ratio than the narrowest at *m/z* 4,900 and a higher ratio at *m/z* 8,519. The ratios ranged from 0.856 to 2.205 in C and 0.956 to 1.045 in D. The vertical scales differ.

At *m/z* 4,900, moving the integration limits while holding the background fixed raised the primary 2 M area ratio from 1.162 to 1.413. Refitting the background raised it further to 2.038. At *m/z* 8,519, moving the limits alone reversed which preparation gave the larger area (0.997 to 1.029). Refitting increased the ratio to 1.086 (Table S7).

At 0 M, moving the limits changed first place in 4 settings. Refitting changed it in 17, restoring the original leader in one of the four. The final leader differed from the original in 19 of 27 settings. At 2 M, moving the limits changed first place in 7 settings and refitting changed it in one more. After both steps, *m/z* 4,900 ranked first in all 27 settings (Figure 3).

### 3.6. Filter radius changed first place at 0 M and signal direction at 2 M

All five principal baseline configurations reversed the height contrast at *m/z* 15,840 (0 M) and 8,519 (2 M). Four also reversed it at 4,900 (2 M). All five ranked *m/z* 7,480 first by area at 0 M. At 2 M, the two flank methods and SNIP selected 4,900 and 8,519, whereas the two top-hat filters selected 8,519 and 7,480 (Figure 5A and Tables S6 and S8).

Varying only the radius of the coordinate-based top-hat filter exposed two effects. At 0 M, reducing the radius from 120 to 96 *m/z* units moved *m/z* 4,900 ahead of 7,480 (2.981 vs 2.955 at 96). At 2 M, *m/z* 8,519 ranked first at radii of 96, 120 and 144 *m/z* units, yet its area ratio crossed unity (0.956, 0.989 and 1.014, respectively, Table S6).

**Figure 5.**
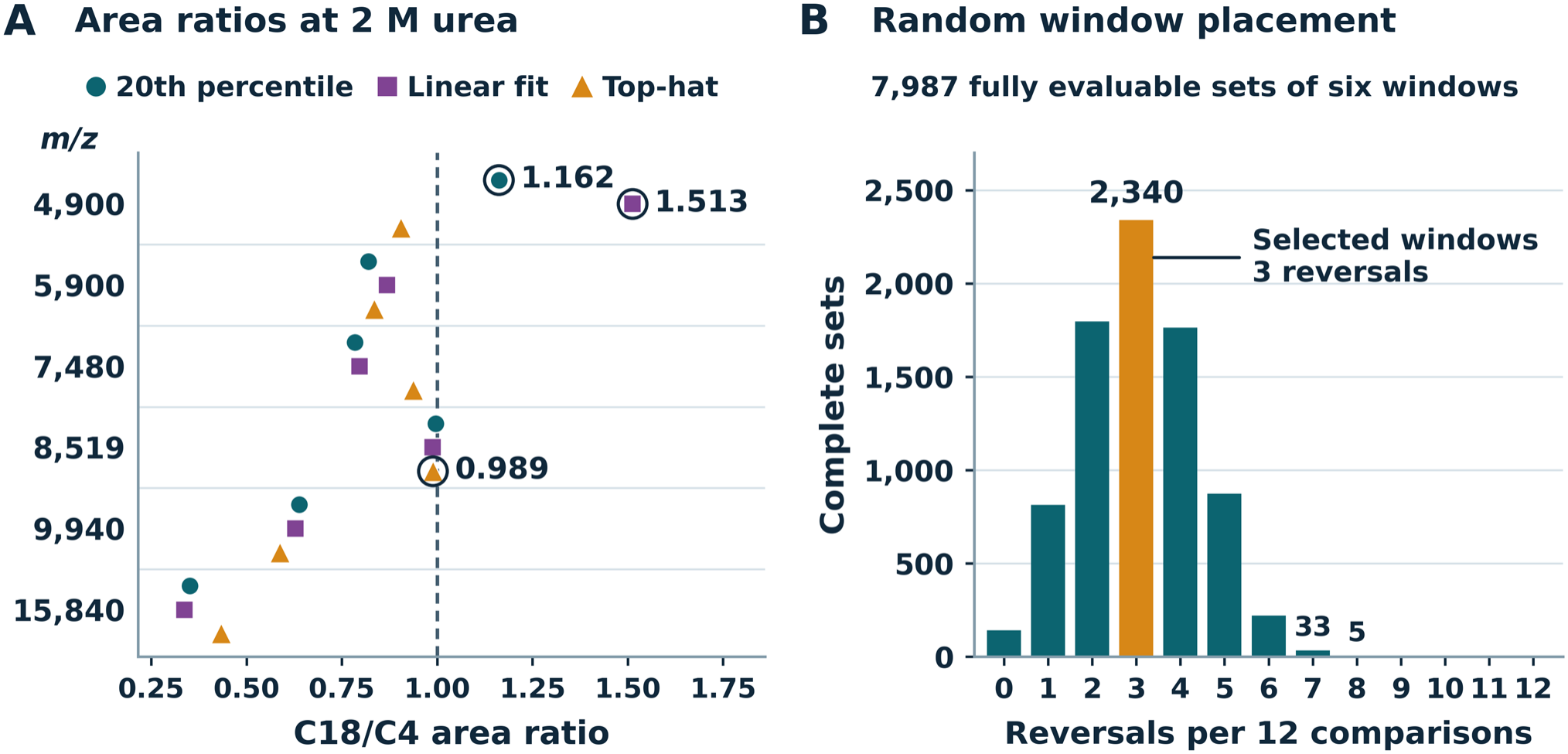
Sensitivity of MALDI-TOF feature prioritization to background estimation and mass-window selection. **(A)** C18/C4 area ratios for three baseline methods across six fixed windows at 2 M urea. Teal circles show linear interpolation between the two flank 20th percentiles, purple squares a least-squares line fitted to all points in both flanks, and orange triangles a morphological white top-hat filter with a radius of 120 *m/z* units. Each method used the same integration limits and only positive residuals. The dashed line denotes equal areas. Rings identify the largest ratio for each method. Both flank methods ranked *m/z* 4,900 first (1.162 and 1.513), whereas the top-hat method ranked *m/z* 8,519 first (0.989). **(B)** Distribution of peak-height reversals after percentile-based background subtraction. A reversal occurred when subtraction changed which preparation had the taller peak. Each random set used six nonoverlapping windows of the original widths at both urea concentrations, giving 12 comparisons. Of 10,000 sets, 7,987 had positive adjusted maxima in both traces for every comparison. The orange bar marks the count observed in the selected windows. Exactly three reversals occurred in 2,340 sets (29.3%), the most frequent outcome. At least three occurred in 5,236 sets (65.6%). All placements used the same four spectra.

Of 10,000 random window sets, 7,987 yielded all 12 height comparisons. The most frequent outcome was three reversals (2,340 sets, 29.3%), matching the selected windows (Figure 5B). Among complete sets, 41.3% of individual comparisons reversed at 0 M and 9.7% at 2 M. The selected windows showed one reversal at 0 M and two at 2 M (Table S9).

### 3.7. Signals near *m/z* 8,500 recurred in hippocampal and cortical spectra

In two hippocampal acquisitions from rat SD3, the centroids near *m/z* 8,500 differed by 2.878 *m/z* units and the instrument reported S/N values of 16 and 11 (Figure 6 and Table 2). Across the four selected intervals, centroid separations ranged from 1.552 *m/z* units near 5,900 to 23.611 near 7,500. A separate cortical sum showed a prominent signal near *m/z* 8,523 (Figure S1A). In SD2, the dominant signals occurred near *m/z* 5,300–5,800 in hippocampus and 8,450 in cortex (Figure S6A,B).

**Figure 6.**
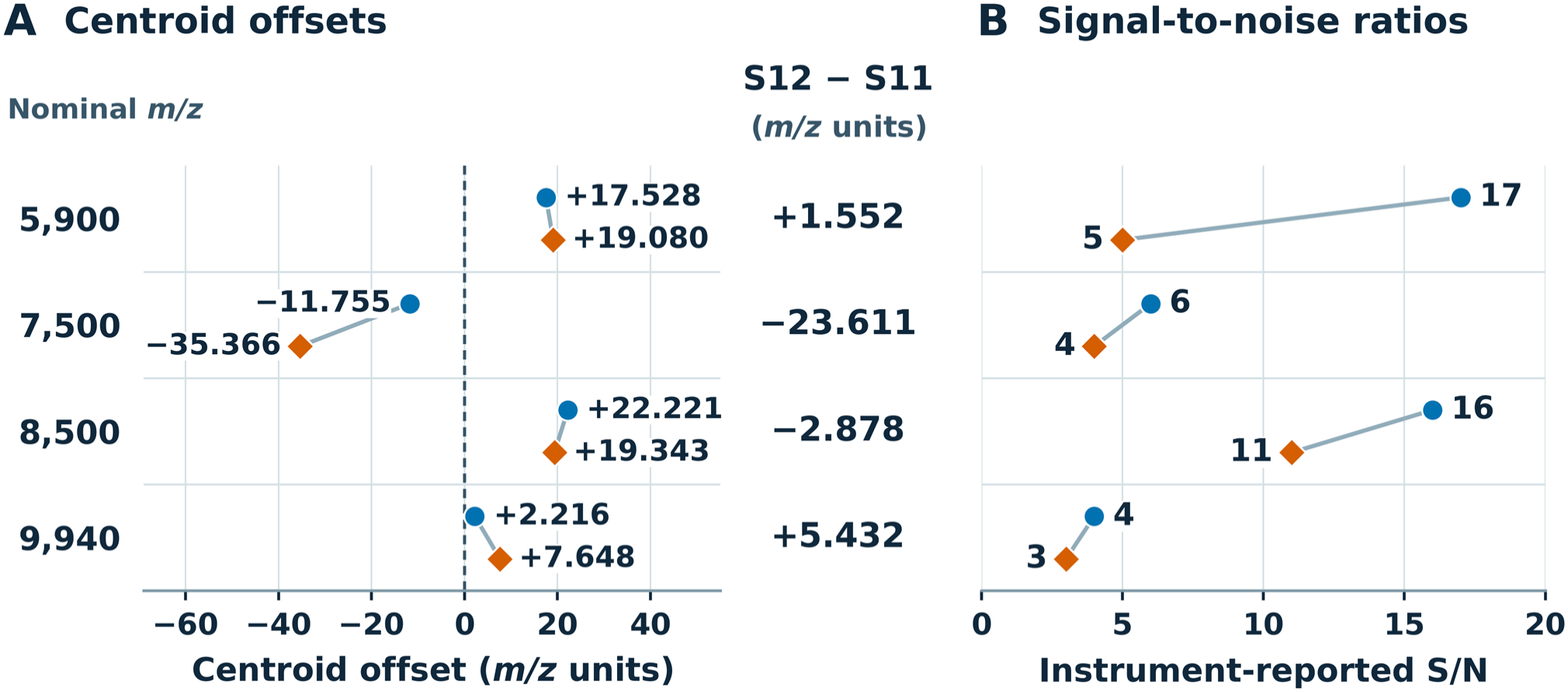
Peak centroid positions and signal-to-noise ratios in two MALDI-TOF acquisitions of rat hippocampal extracts. Blue circles denote S11 (200 laser shots) and orange diamonds denote S12 (C18 cleanup, 0 M urea, 220 laser shots). Both positive-ion linear spectra came from the same Sprague–Dawley rat (SD3). Lines connect measurements within each nominal mass interval. **(A)** Each offset equals the measured centroid minus the nominal *m/z* listed at left. The dashed line marks zero offset. Labels beside the points give individual offsets, and the middle column gives the signed centroid difference (S12 − S11). Absolute differences ranged from 1.552 to 23.611 *m/z* units, with the largest separation near *m/z* 7,500. **(B)** Instrument-reported signal-to-noise ratios (S/N) for the same four pairs. Near *m/z* 8,500, the centroids were 8,522.221 and 8,519.343, with S/N values of 16 and 11 for S11 and S12, respectively. The nominal coordinates identify spectral intervals. Offsets from these coordinates do not measure mass accuracy, and similar centroids alone cannot establish molecular identity. The original overlays appear in Figure S6C,D and the measurements in Table 2.

**Table 2.** Selected centroids and S/N in the two SD3 hippocampal spectra.

| **Approximate *m/z*** | **S11 centroid (*m/z*)** | **S11 S/N** | **S12 centroid (*m/z*)** | **S12 S/N** | **Absolute Δ (*m/z*)** |
|---|---|---|---|---|---|
| 5,900 | 5,917.528 | 17 | 5,919.080 | 5 | 1.552 |
| 7,500 | 7,488.245 | 6 | 7,464.634 | 4 | 23.611 |
| 8,500 | 8,522.221 | 16 | 8,519.343 | 11 | 2.878 |
| 9,940 | 9,942.216 | 4 | 9,947.648 | 3 | 5.432 |

Differences are absolute values calculated from the S11 and S12 peak lists. S12 lists both *m/z* 5,919.080 (S/N 5), used here, and 5,950.169 (S/N 3), annotated in Figure S6D. Recurrence alone cannot establish molecular identity.

### 3.8. Cortical peak intensity and instrument S/N disagreed near *m/z* 16,800

Intensity and instrument S/N favored the same acquisition in five of six cortical comparisons (Figure 7 and Table 3). Near *m/z* 16,800, ES10 had 2.73 times the intensity of ES50 (2,203 vs 806 a.u.) but only 0.85 times its S/N (11 vs 13). The corresponding log₂ ratios were +1.45 and −0.24.

**Figure 7.**
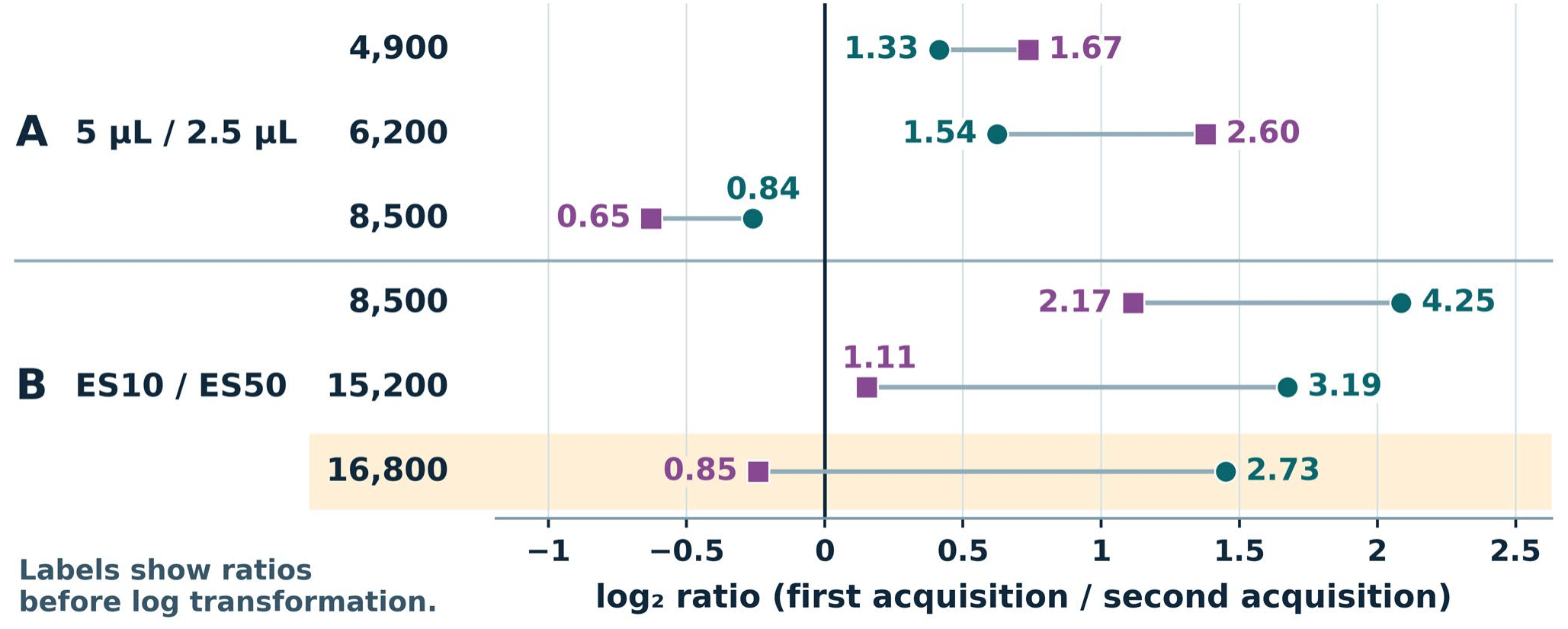
Peak intensity and signal-to-noise ratios across MALDI-TOF acquisitions of rat cortical extracts. Each positive-ion linear spectrum of rat cortex (SD2 C1) comprised 200 laser shots. Teal circles show peak intensity ratios and purple squares show ratios of instrument-reported signal-to-noise values (S/N). Lines connect the two measures at each nominal *m/z* listed at left. **(A)** Ratios for 5 µL versus 2.5 µL at *m/z* 4,900, 6,200 and 8,500. **(B)** Ratios for ES10 versus ES50 at *m/z* 8,500, 15,200 and 16,800. Positions show log₂ ratios (first acquisition/second acquisition). Labels give the untransformed ratios. The vertical line marks equality. Points to the right favor the first acquisition and those to the left favor the second. Only the shaded pair at *m/z* 16,800 crosses this line. ES10 had 2.73 times the ES50 intensity but only 0.85 times its S/N. The acquisition labels do not establish proportional protein loading (Table 3).

**Table 3.** Intensity and S/N in selected cortical spectra.

| **Records A and B** | **Approximate<br>*m/z*** | **Intensity (a.u.)<br>A and B** | **S/N<br>A and B** | **Intensity<br>ratio A/B** | **S/N<br>ratio A/B** |
|---|---|---|---|---|---|
| 5 and 2.5 µL | 4,900 | 11,130 and 8,350 | 30 and 18 | 1.33 | 1.67 |
| 5 and 2.5 µL | 6,200 | 6,614 and 4,292 | 13 and 5 | 1.54 | 2.60 |
| 5 and 2.5 µL | 8,500 | 4,056 and 4,857 | 11 and 17 | 0.84 | 0.65 |
| ES10 and ES50 | 8,500 | 4,105 and 967 | 13 and 6 | 4.25 | 2.17 |
| ES10 and ES50 | 15,200 | 2,259 and 708 | 10 and 9 | 3.19 | 1.11 |
| ES10 and ES50 | 16,800 | 2,203 and 806 | 11 and 13 | 2.73 | 0.85 |

A/B follows column 1. ES10 and ES50 are acquisition labels.

The 5 µL/2.5 µL intensity ratio was 1.54 near *m/z* 6,200 and 0.84 near *m/z* 8,500 (Figure 7A). The peaks reversed order between acquisitions. The 6,200/8,500 intensity ratio was 1.63 at 5 µL and 0.88 at 2.5 µL.

### 3.9. Qualitative higher-range spectra

Broad envelopes appeared near *m/z* 22,000–28,000, 34,000–39,000, 43,000 and 51,000 (Figures S2 and S3C,D). These positions are approximate because the calibration check lacked a resolved standard.

### 3.10. Integration preserved the leading pair in SD1 but changed it in SD3

We ranked signals within each regional spectrum using five shared windows (Table 4). The SD3 export began above the *m/z* 4,900 window. In SD1, integration changed first place in all 27 settings while preserving the pair. In SD3, subtraction moved *m/z* 8,519 ahead of 5,900 in all 27 settings. Integration retained 8,519 in first place but changed second place in 26. In cortex, subtraction kept 8,519 first and replaced 7,480 with 9,940 in second place throughout (Table S10).

In SD1, *m/z* 15,840 had a smaller adjusted height than 8,519 (760.3 vs 1,012.7 a.u.) but a greater effective width (83.98 vs 60.24 *m/z* units) and area (63,850 vs 61,001 a.u. × *m/z*). All 27 settings assigned a wider window to 15,840. With equal half-widths of 50 or 85 *m/z* units and the primary flank rule, the 15,840/8,519 area ratio fell from 1.047 to 0.733 or 0.947, respectively (Table S10C).

**Table 4.** Leading mass windows within four regional spectra.

| **Regional profile** | **Recorded height** | **Adjusted height** | **Adjusted area** | **Pair changes<br>Correction** | **Pair changes<br>Integration** |
|---|---|---|---|---|---|
| Hippocampus SD1 | 8,519 | 8,519 | 15,840 | 27/27 | 0/27 |
| Hippocampus SD2 | 8,519 | 8,519 | 8,519 | 27/27 | 19/27 |
| Hippocampus SD3 | 5,900 | 8,519 | 8,519 | 11/27 | 26/27 |
| Cortical sum | 8,519 | 8,519 | 8,519 | 27/27 | 2/27 |

The first three numerical columns give the leading *m/z* at all 27 settings. The last two count changes in pair membership. These rankings use signals within each spectrum. The regional profiles lack matched C18/C4 pairs.

#### Only two calculated ion masses fell within the observed apex ranges

Five of 13 calculated masses for singly protonated forms fell inside a primary window. Only those of acetylated acyl-CoA-binding protein and apo β1-globin fell within the corresponding apex ranges (Table 5). The calculated ubiquitin mass lay 35.5 *m/z* units from the nearest apex. Reducing each half-width by 10 *m/z* units excluded ubiquitin and acetylated thymosin β10. None of the five modeled intact, singly protonated myelin basic protein isoforms fell inside a primary window (Table S11).

**Table 5.** Calculated rat protein ion masses and observed MALDI-TOF apex positions.

| **Center<br>(*m/z*)** | **Adjusted apices<br>(min–max)** | **Modeled form inside the<br>primary window** | **[M + H]<sup>+</sup><br>(*m/z*)** | **Nearest<br>\|Δ*m/z*\|** |
|---|---|---|---|---|
| 4,900 | 4,909.9–4,922.8 | Acetylated thymosin β10 | 4,937.5 | 14.6 |
| 5,900 | 5,915.0–5,921.9 | None in this panel | — | — |
| 7,480 | 7,473.7–7,494.7 | Neurogranin, unmodified | 7,497.3 | 2.6 |
| 8,519 | 8,508.7–8,530.2 | Ubiquitin monomer | 8,565.7 | 35.5 |
| 9,940 | 9,925.1–9,952.5 | Acetylated acyl-CoA-binding protein | 9,939.2 | 4.5 |
| 15,840 | 15,828.8–15,869.1 | Apo β1-globin | 15,849.0 | 12.0 |

Ranges span four adjusted apices at setting 14. Distances to the nearest apex use unrounded values. Neither a window nor an apex range defines a mass tolerance for identification. Table S11 lists the modeled forms and accessions.

## 4. Discussion

### 4.1. First place and shortlist membership capture different processing effects

When a laboratory can pursue two features, a change in first place is an unreliable trigger for reviewing the shortlist. After background correction, the leader stayed first in 7 rankings in which the pair changed. Conversely, first place changed in 26 rankings in which the pair stayed intact (Supporting Information, p S-1).

At 0 M urea, the recorded C18/C4 height ratio at *m/z* 5,900 narrowly exceeded that at 7,480 (2.346 vs 2.322 at setting 14). Subtraction lowered the first ratio to 2.063 and raised the second to 3.269. The shortlist changed from 4,900 and 5,900 to 4,900 and 7,480. All three windows continued to favor C18. The only reversal in signal direction occurred at 15,840, which remained last (Table 1).

For the 2 M pair, both leading features switched from larger recorded heights in C4 to larger adjusted heights in C18. The pair remained intact. Signal direction and shortlist membership therefore convey complementary information. The two pairs of spectra cannot establish a urea effect.

A review restricted to the original top three would also have missed the only replacement after integration. At 2 M and setting 25, *m/z* 5,900 ranked fourth by adjusted height (ratio 0.7758). Its area ratio of 0.8847 moved it above both 7,480 and 4,900, even though C4 still gave the larger area (Figure S4B). A screen should rerank the entire panel whenever the processing rule changes.

Gonçalves and colleagues assessed reproducibility of tissue discrimination across imaging laboratories.^7^ Our analysis asks which features would advance within a fixed panel. The answer depends on the quantity ranked. In the SD3 hippocampal spectrum, integration retained the leader but changed its companion in 26 of 27 settings (Table 4). The stability of pairs ranked by C18/C4 ratio need not extend to rankings within a single trace.

### 4.2. The relevant margin depends on the number of targets

The smallest margin need not coincide with an exchange. Among the 12 exchanges, the closest area ratios would tie after opposing changes of 0.114% each (Table S4). At 0 M and setting 10, *m/z* 7,480 remained first after integration, yet its area ratio barely exceeded that of 4,900 (3.48384 vs 3.48051). Opposing changes of only 0.048% would tie them.

For a two-feature decision, the relevant comparison moves to second and third place. At 2 M and setting 25, opposing changes of 7.05% would tie the leading area ratios, but only 1.63% would tie second and third (Figure S4B and Table S4). These thresholds describe a specified perturbation. Their practical significance depends on independently measured repeatability.

Across replicate preparations, calculate the log ratio of two competing C18/C4 responses in a fixed feature order (eq 4). Its sign then identifies the leader. Sorting the two ratios by size before taking their quotient would conceal exchanges. Track entry into the pair separately across all eligible windows.

### 4.3. Why a stable rank can conceal a reversal in signal direction

Multiplying each spectrum by its own positive constant scales every C18/C4 ratio by the same factor under the local background rule (eqs 1-4). A ratio can cross unity while retaining its rank. Local subtraction can instead affect windows differently. At *m/z* 15,840 and 0 M, the C18 background exceeded the C4 background by 302.6 a.u., more than the 223.0 a.u. difference in recorded height (Figure 2A,B). Recalculating the maximum after subtraction also matters when the apex shifts (Supporting Information, p S-13).

Filter scale matters even when two methods select the same pair. At 2 M, both top-hat implementations ranked *m/z* 8,519 first by area. A radius of 100 samples spans about 16.7 *m/z* units on either side of this peak and gave a ratio of 1.243 (Table S8). The coordinate-based filter at a radius of 120 *m/z* units gave 0.989 (Figure 5A). Increasing the latter radius to 144 *m/z* units changed which preparation gave the larger area without changing the leader (Table S6). Reporting the filter name alone leaves both the scale and the units ambiguous.

Randomly placed windows can include shoulders or sloping backgrounds. In the 7,987 complete sets, reversals were more frequent when a flank equaled or exceeded the window maximum in at least one trace (26.9%) than when both maxima exceeded their flanks (21.7%). All 12 selected comparisons met the latter criterion (Table S9). The random placements provide context for the observed count of three reversals. They neither identify which ranks changed nor estimate reversal frequencies in new specimens.

### 4.4. Effective width and window placement explain changes after integration

The seven exchanges at 2 M reflect the different contributions of effective width at *m/z* 4,900 and 8,519 (eq 5 and Table S4). Effective width describes the signal captured inside the integration window. Overlapping signals complicate quantification by height or area.^9^ An unresolved shoulder or a truncated peak could therefore alter effective width without any physical narrowing of an individual peak.

At *m/z* 8,519, a 12.2% greater adjusted height in C18 almost exactly offset an 11.2% smaller effective width, leaving the C18 area 0.32% smaller (Figure 2D). Both residuals were positive throughout the primary window. Lowering the fitted C18 background uniformly by 1.13 a.u. would have equalized the areas (eq 3). This calculation gives the offset needed for a tie. The actual baseline error is unknown.

Moving an integration window can also change the data used to fit the background. At *m/z* 4,900 and 2 M, moving the limits alone raised the ratio by 0.251. Refitting added 0.624 (Table S7, unrounded differences). This dependence helps explain the rationale for joint estimation of baselines and peaks.^8^ Recentering may capture different ions in each preparation. Greater agreement in signal direction after recentering therefore cannot establish improved recovery.

Varying all half-widths by the same amount preserves their original differences. In the SD1 hippocampal spectrum, the wider window at *m/z* 15,840 led by area at every setting. Equalizing the widths favored 8,519 in 16 of 18 comparisons after refitting (Table S10C). Testing equal widths can reveal a dependence that uniform changes in width leave undetected.

### 4.5. From spectral features to candidate proteins

A screen based on intensity alone can advance a signal that is less readily distinguished from its background. Near *m/z* 16,800 in cortex, ES10 gave 2.73 times the intensity of ES50 but only 0.85 times its instrument-reported S/N (Figure 7B and Table 3). In the primary spectra, adjacent flank residuals were correlated (median lag-one correlation 0.952 across 48 flanks). The local S/N proxy can flag a variable background. Blanks and pooled controls are needed to evaluate detectability independently.^10,15^

Regional recurrence provides a reason to investigate a feature, but its identity requires separate evidence. Two hippocampal centroids near *m/z* 8,500 differed by only 2.878 units, and a cortical sum showed a prominent signal nearby (Figure 6, Figure S1A and Table 2). Although the calculated ubiquitin ion fell inside the 8,519 window, it lay 35.5 units from the nearest primary adjusted apex (Table 5). Matching a window to a reference mass alone could therefore direct follow-up to the wrong protein.^2,14–16^

### 4.6. Repeatability across spots, preparations and batches

Variable ZipTip elution, ion suppression and uneven incorporation of analytes into matrix crystals can alter individual signals.^3,4^ Small, off-center crystals can be difficult to sample consistently. Comparing 20 shots at one position with four shots at each of five positions would test the effect of spatial coverage at a fixed shot count (Figure S5A,B). A separate comparison could then determine whether additional shots improve repeatability enough to justify the acquisition time.

Acidic matrices can promote protein protonation to form [M + H]^+^ in positive-ion MALDI.^17^ Competing species also influence ion yield.^3,17^ Matching the matrix formulation and batch within each C4/C18 pair would help isolate variation introduced by cleanup. A pooled brain extract carried through both preparations on each plate could reveal shifts in signal direction or shortlist membership across batches.

Two comparisons could distinguish variation across acquisitions from sensitivity to processing. Applying one fixed rule to independent elutions and replicate spots would measure how often the selected features change across acquisitions. Reprocessing each pair of spectra would then reveal whether the same windows remain sensitive to background correction or integration limits.

### 4.7. Potential for semi-high-throughput protein screening

A semi-high-throughput workflow could combine parallel ZipTip cleanup with automated ranking and selective review. For each pair of C4 and C18 spectra, the software could test alternative processing settings without consuming more extract. A batch report could identify which preparation gave the larger signal, which windows would advance and how far the last selected feature lay above its closest competitor. If two candidates can advance, a reproducible pair could proceed to confirmation even when its members exchange places. Entry of a third feature would prompt inspection of the competing peaks and their local backgrounds.

Tiss and colleagues reported robotic ZipTip preparation of up to 90 plasma or serum aliquots in approximately 30 min.^18^ This timing covers preparation alone. For brain extracts, throughput should count independent specimens yielding reproducible shortlists per day, including controls, repeat acquisitions and review. A prospective study could compare selective review with manual review of every spectrum. Repeating a random subset of specimens that passed automated review would reveal how often an independent preparation changes the pair.

### 4.8. Implications for neuropathology

A tissue bank could screen anatomically matched extracts and reserve adjacent sections for localization. Only a C18/C4 ratio above 1 indicates a larger C18 signal. Neither that contrast nor first place establishes enrichment in a lesion. Histology and MALDI imaging can recover spatial information lost during homogenization.^1,2^

Even a low-ranked feature could help assess tissue composition. At 0 M, background subtraction reversed the C18/C4 height contrast at *m/z* 15,840 in every setting, yet the window remained last (Table 1). The calculated mass of apo β1-globin fell within the range of measured apices (Table 5), raising the possibility that residual blood contributed to this signal. Investigators could first seek a matching intact mass and globin-specific fragments in the same fractions.^14,16^ If the assignment were confirmed, they could test whether the signal tracked erythrocyte content on adjacent sections.

A human imaging study illustrates why this distinction matters. In occipital cortex, Kakuda and colleagues localized amyloid-β(1–42) predominantly to parenchymal plaques and amyloid-β(1–40) to leptomeningeal vessels and arterioles.^19^ A dissection containing more vascular tissue could change the relative signals of these peptides without any change in abundance within either compartment.

Once a protein has been identified, a study of lesion burden could use the same targeted assay in all specimens from a defined region, including those in which the original feature ranked poorly. Histology or MALDI imaging of adjacent sections could then help distinguish a lesion-associated signal from variation in the proportions of tissue compartments.^1,2,16,20^ Diagnostic evaluation would require independent clinical specimens, a defined intended use and a reference standard.^21^

### 4.9. Practical recommendations

#### Define the decision before acquisition

Specify whether the goal is a preferential C18 response or a difference in either direction. The ranking used here favors larger C18/C4 ratios. Prespecify the number of candidates, window coordinates, background rule and criteria for retaining spectra.

#### Measure repeatability

In a pilot with 3-5 independent rats, split each extract across C4 and C18 at 0 and 2 M. Match the matrix within pairs, prepare two independent eluates per condition and randomize duplicate spots. Retain all runs. Estimate variability among spots, cleanups and animals separately (Supporting Information, “Proposed pilot for independent validation”).

#### Rerank the full panel

For one candidate, report the two leading ratios and their margin. For two candidates, also report the third ratio and its separation from the second. Check membership across settings and compare the margins with repeatability across independent preparations.

#### Confirm molecular identity

Prioritize *m/z* 15,840 for the background reversal, 8,519 for the height–area discrepancy and 4,900 with 7,480 for the rank exchange. Track each feature across fractions by intact mass and obtain sequence-specific fragments. Peptides from an unfractionated digest alone cannot assign an intact peak.^16,20^

## 5. Scope and limitations

Each of 54 rankings comprised six C18/C4 ratios, giving 324 comparisons per measure from four spectra. The 27 settings at each urea concentration reused the same two traces. The six windows were chosen retrospectively. Random placements sampled other regions of these traces. Neither analysis estimates between-specimen variability, analyte recovery or a sorbent–urea interaction.

Transfer to semi-high-throughput screening depends on repeatability across elutions, spots, batches and tissue regions. The selected profiles cannot establish how often a specimen would need review or reacquisition. The regional spectra lack matched cleanup pairs, and their independence from the primary specimens is uncertain. The reference masses support hypotheses that require orthogonal confirmation.

## 6. Conclusions

The number of features that can advance to identification determines which rank changes matter. When two can advance, a stable leader can conceal a replacement, and a close contest for first place can leave both candidates secure. To distinguish these outcomes, re-rank every eligible window and report the margin between the last selected feature and the first excluded one.

A semi-high-throughput screen could direct review to spectra in which processing changes the selected features or the margin is small relative to measured repeatability. Its value depends on how many independent specimens yield reproducible shortlists per day. In neuropathology, a reproducible shortlist could guide protein identification in scarce extracts while preserving adjacent sections to determine where those proteins occur relative to lesions.

## Supporting Information

Acquisition records, worked calculations, processing comparisons, proposed validation design, Tables S1-S11 and Figures S1-S6 (PDF). Exported spectra, reference sequences, analysis code, numerical results and figure files (ZIP).

## Notes

The authors declare no competing financial interest.

## For Table of Contents Only

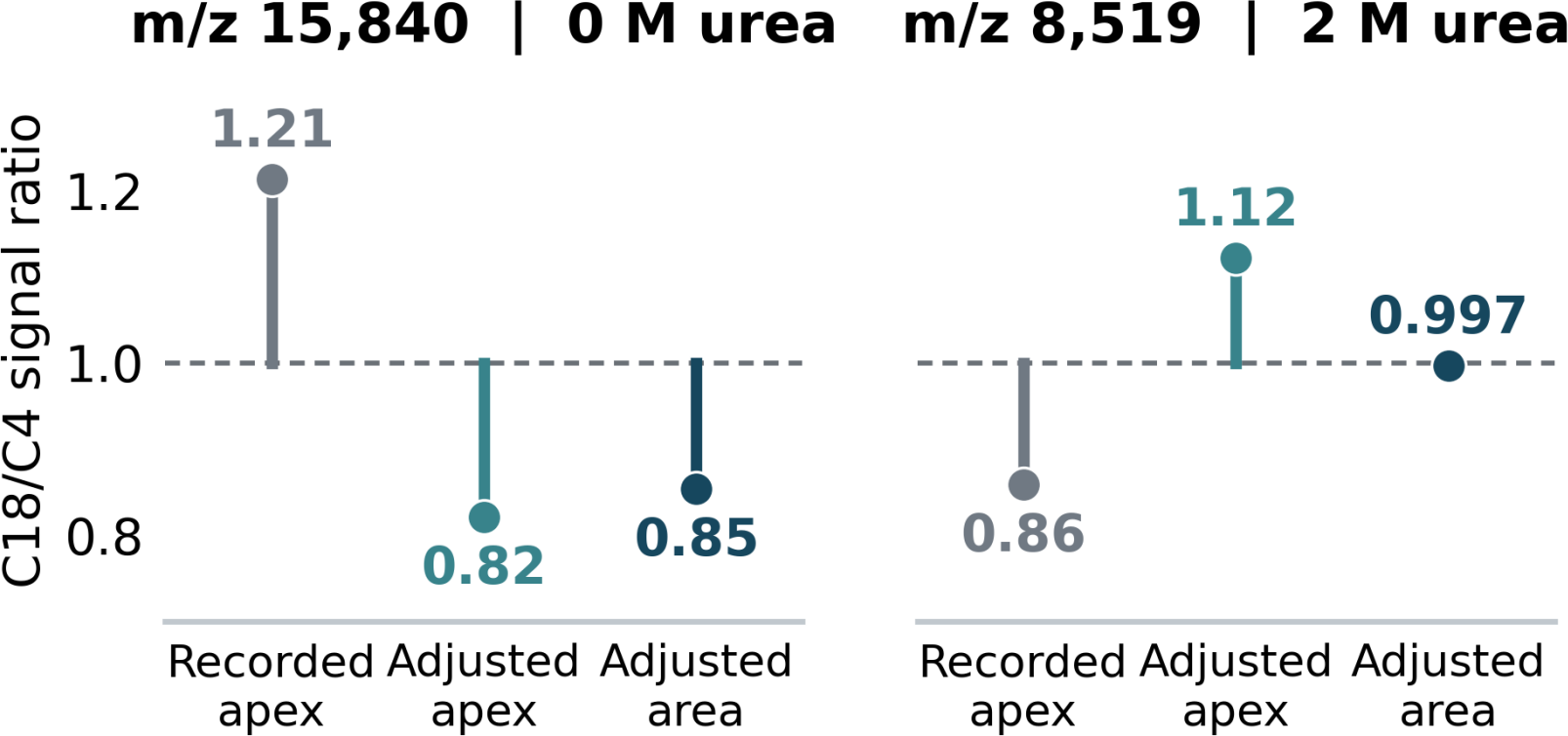

## Supporting Information

### Changes in first place and two-feature shortlist membership

At each urea concentration, we ranked six C18/C4 ratios at 27 settings. Each row partitions the same 54 rankings into four mutually exclusive outcomes. A switch between first and second changes the leader while preserving the pair.

| **Processing step** | **Both changed** | **Leader only** | **Pair only** | **Neither** |
|---|---|---|---|---|
| Background correction | 20 | 26 | 7 | 1 |
| Peak integration | 0 | 12 | 1 | 41 |

Subtraction changed the pair in **27 of 54** rankings, all at 0 M. Switching from adjusted height to fixed-window area changed the pair in **1 of 54** rankings (2 M, setting 25). The 27 settings reuse one pair of spectra at each concentration (Figure S4 and Table S4).

Unprefixed figure, table and equation numbers refer to the main article.

### Archive source index

#### Instrument records

S1–S12 identify printouts. Page numbers in the index refer to the original printouts. SD1-SD3 are specimen labels. We counted duplicate scans once. Table S1 separately identifies the workbook traces used in Table 1.

| **Record** | **Pages** | **Acquisitions and use in the manuscript** |
|---|---|---|
| **S1** | 12 | SD2 hippocampus and cortex (pp. 2–5, 8–11), standards (pp. 1, 6–7) and blank (p. 12). Figure S3C uses p. 4 and Figure S6A,B uses pp. 8 and 10. We excluded a duplicate. |
| **S2** | 8 | C4, 0 M urea. Lower-range single and summed spectra (pp. 1–7) and higher-range sum (p. 8). |
| **S3** | 8 | C4, 4 M urea. Lower range (pp. 2–5) and higher range (pp. 1, 6–8). |
| **S4** | 6 | C18, 0 M urea. Lower range (pp. 1–5), including the 240-shot sum, and higher range (p. 6). |
| **S5** | 2 | Lower- and higher-range C18 controls. Figure S3B uses p. 1. |
| **S6** | 3 | C18, 2 M urea. Lower range (pp. 1–2) and higher range (p. 3, Figure S3D). |
| **S7, S8** | 8 each | Duplicate records for C18, 4 M urea. Lower range (pp. 1–7) and higher range (p. 8). |
| **S9** | 33 | Matrix trials labeled SA and sDHB (pp. 1–16), 5 µL cortex (pp. 17–23), control (p. 24) and 2.5 µL cortex (pp. 25–33). Figure S3A uses p. 18. Figure 7A and Table 3 use pp. 18 and 26–27. |
| **S10** | 13 | Cortex ES10 (pp. 1–8) and ES50 (pp. 9–13). Figure 7B and Table 3 use pp. 2 and 10–11. |
| **S11** | 2 | SD3 hippocampus, 200 shots. Overlay (p. 1, Figure S6C) and peak list (pp. 1–2, Figure 6 and Table 2). |
| **S12** | 1 | SD3 hippocampus, C18, 0 M urea, 220 shots. Overlay (Figure S6D) and peak list (Figure 6 and Table 2). The original “rep 2” label denotes a technical acquisition. |

#### Technical repeats

Records S2 and S4 include individual and summed spectra. Record S12 identifies a repeat acquisition. The archive does not link these records to individual replicate spots for the four primary traces. It contains no separate C4 printout at 2 M. The number of attempted spots and the fraction retained are unknown.

#### TA30 solvent

We prepared 0.1% (v/v) aqueous trifluoroacetic acid (TFA) by adding 1 mL of TFA to 999 mL of Milli-Q water. Mixing 30 mL of acetonitrile with 70 mL of the aqueous solution gave nominal concentrations of 30% acetonitrile and 0.07% TFA (v/v).

#### Matrix formulations

We prepared separate saturated solutions of super-DHB (sDHB) and α-cyano-4-hydroxycinnamic acid (CHCA) in TA30 and dissolved 2,5-dihydroxybenzoic acid in TA30 at 20 mg/mL. We saturated ethanol (SA1) and TA30 (SA2) separately with sinapinic acid. Record S9 documents the matrix trials. Individual primary profiles lack matrix and batch assignments.

**Table S1.**
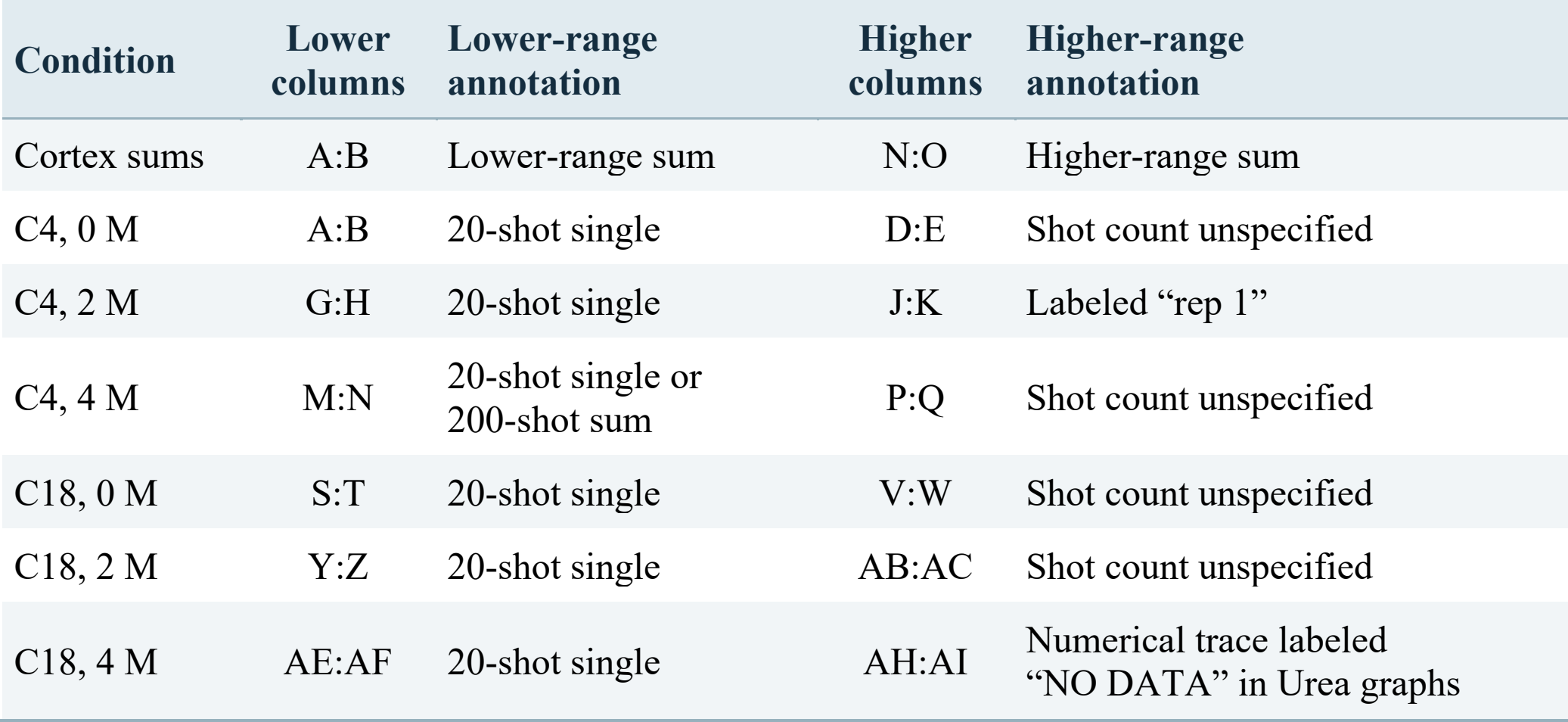
Workbook sources and acquisition annotations.

#### Source columns

Each pair lists *m/z* followed by intensity in “Urea Raw Data” or, for the cortical sums, “Cortex Spectra (will reshoot al” (worksheet name as stored). Lower- and higher-range profiles contain 92,155 and 120,787 points, respectively.

#### Conflicting annotations

For C4 at 4 M, “Urea Raw Data” O1 states 20 shots and “Urea graphs” C45 states 200. For C18 at 4 M, “Urea graphs” AL45 states “NO DATA” despite values in AH:AI. We excluded that higher-range trace (Figure S2F).

#### Selection

When repeats were available, we visually compared peak intensity, baseline noise and peak diversity. We retained one profile with a smooth baseline and a peak pattern judged representative of each condition.

**Table S2.** Integrated areas in the lower-range preparation spectra.

| **Nominal *m/z*** | **C4, 0 M** | **C18, 0 M** | **C4, 2 M** | **C18, 2 M** | **C4, 4 M** | **C18, 4 M** |
|---|---|---|---|---|---|---|
| 4,900 | 13,117 | 43,489 | 6,470 | 7,520 | 9,579 | 24,329 |
| 5,900 | 11,786 | 28,905 | 5,011 | 4,111 | 1,486 | 11,266 |
| 7,480 | 27,758 | 98,319 | 14,216 | 11,156 | 1,971 | 23,685 |
| 8,519 | 104,541 | 184,218 | 34,817 | 34,704 | 15,962 | 35,528 |
| 9,940 | 38,040 | 62,895 | 9,846 | 6,290 | 3,889 | 8,573 |
| 15,840 | 39,261 | 33,545 | 13,575 | 4,770 | 3,723 | 2,856 |

We integrated positive residuals in fixed windows at setting 14. Areas are rounded to the nearest a.u. × *m/z*. We used unrounded values for Table 1. The 4 M columns support only qualitative comparisons within each spectrum.

#### Exploratory 4 M profiles

Recorded peaks at *m/z* 4,900 exceeded those at 8,519 in C4 (599 vs 583 a.u.) and C18 (917 vs 807 a.u.). Subtraction reversed the order in C4 (192.6 vs 252.1 a.u.) and C18 (417.3 vs 533.4 a.u.).

### Worked example for Table 1 and Figure 2D

#### Peak at *m/z* 8,519 in 2 M urea

We used one C4 and one C18 profile. At setting 14, the window half-width was 50 *m/z* units and each flank spanned 35 units. Equation numbers refer to the main article.

##### 1. Estimate the local background for each trace

The interval from *m/z* 8,469 to 8,569 contains 599 points. The left flank covers 8,434 ≤ *m/z* < 8,469 and the right covers 8,569 < *m/z* ≤ 8,604. For each trace, we paired each flank’s median coordinate (8,451.484 or 8,586.422) with its 20th-percentile intensity, calculated by linear interpolation. The line through these two points estimates the background (eq 1).

##### 2. Measure peak height and area

| **Measurement** | **C4** | **C18** |
|---|---|---|
| Left and right 20th percentiles (a.u.) | 401.0 and 484.0 | 158.0 and 284.6 |
| Recorded peak height (a.u.) | 1,001 | 860 |
| Background at the recorded apex (a.u.) | 441.341 | 231.898 |
| Maximum height after subtraction (a.u.) | 559.659 | 628.102 |
| Effective width (*m/z* units) | 62.210 | 55.252 |
| Integrated positive area (a.u. × *m/z*) | 34,816.64 | 34,703.97 |

We subtracted the background point by point and located the largest residual (eq 2). Both maxima retained their original positions in this example. We integrated the positive part of the residuals over 598 trapezoids using the actual spacing of successive coordinates (eq 3). All residuals here were positive.

##### 3. Divide C18 by C4 and compare the results

###### Recorded height

860 / 1,001 ≈ 0.859. The recorded peak was taller in C4.

###### Adjusted height

628.102 / 559.659 ≈ 1.122. Subtracting the larger C4 background reversed the order.

###### Area

34,703.97 / 34,816.64 ≈ 0.997. The C18 peak was taller after correction but had a 0.32% smaller area because its effective width was smaller (eq 5). We calculated all ratios before rounding.

###### Equal areas

The sampled span was 8,568.848 − 8,469.104 = 99.744 *m/z* units. Lowering the C18 background uniformly by (34,816.64 − 34,703.97)/99.744 ≈ 1.13 a.u. would equalize the areas. The actual baseline error is unknown.

##### 4. Distinguish the direction of the ratio from its rank

We combined half-widths of 40, 50 or 60 with flank widths of 25, 35 or 45 *m/z* units and the 10th, 20th or 50th percentile. The area ratio ranged from 0.956 to 1.045. It exceeded 1 in 12 of 27 settings (Table 1A) and ranked first among the six ratios in 8 of 27 (Figure S4B). A ratio above 1 favors C18, whereas rank 1 identifies the largest ratio across windows. Neither count measures variation across specimens.

**Figure S1.**
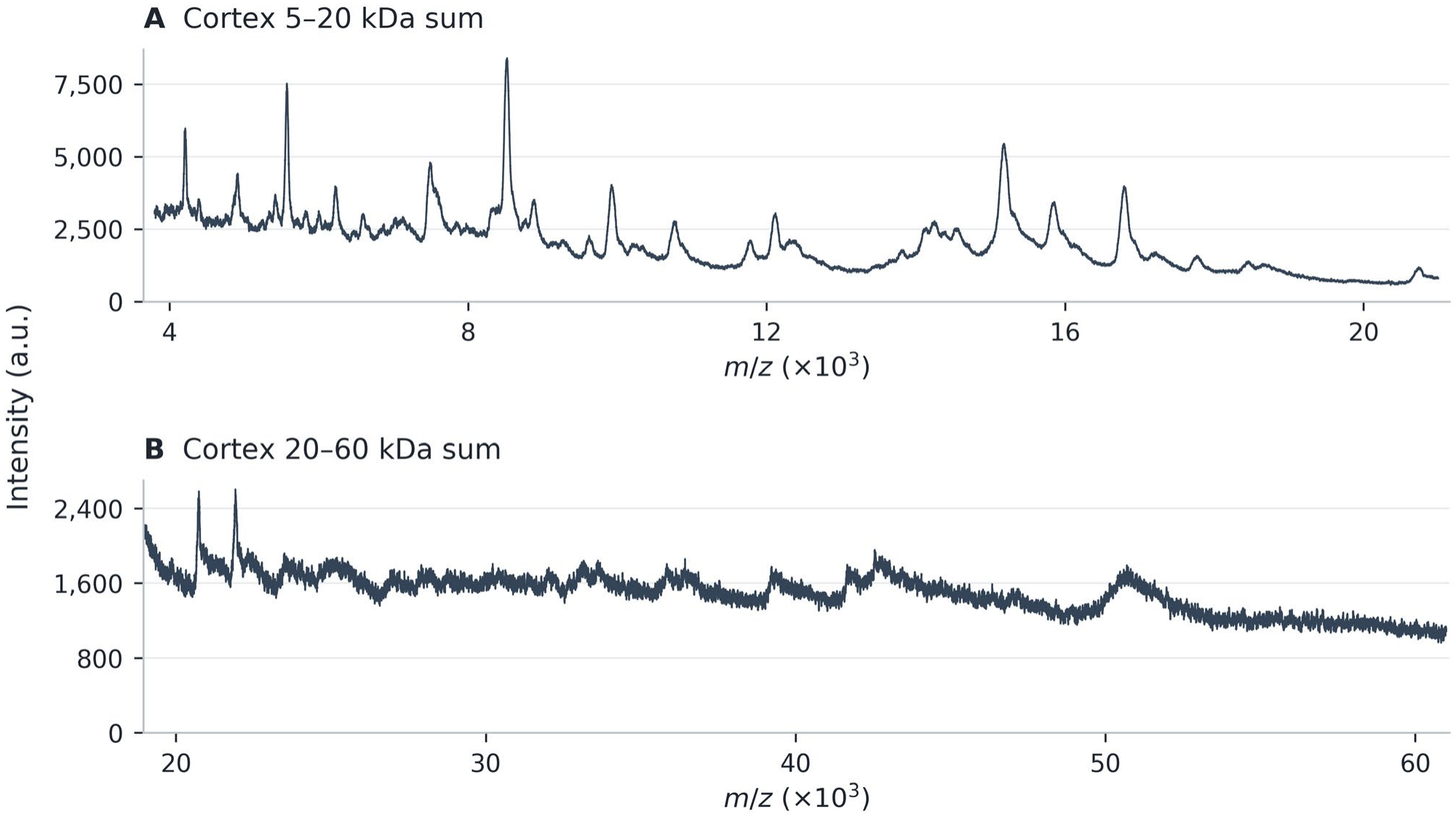
Cortical spectra exported from the preparation workbook. **(A)** Lower-range sum of positive-ion linear MALDI-TOF spectra of rat cortex. The largest recorded intensity was 8,402 a.u. at *m/z* 8,523.407. This trace supplied the cortical measurements in Tables 4 and S10. **(B)** Higher-range cortical sum, shown for qualitative comparison. The 5-20 and 20-60 kDa labels refer to nominal acquisition ranges. Both panels retain the exported *m/z* coordinates (Table S1). Intensity is in arbitrary units (a.u.) on separate vertical scales.

### Panel A. Effect of including the sixth cortical window

| **Center (*m/z*)** | **Recorded height rank** | **Adjusted height rank** | **Adjusted area rank** |
|---|---|---|---|
| 4,900 | 3 | 4 | 5 |
| 5,900 | 6 | 6 | 6 |
| 7,480 | 2 | 3 | 4 |
| 8,519 | 1 | 1 | 1 |
| 9,940 | 4 | 2 | 2 |
| 15,840 | 5 | 5 | 3 |

At setting 14, *m/z* 8,519 ranked first throughout. Subtraction moved 9,940 ahead of 7,480. Including the 4,900 window preserved the leading pair for each measure in the five-window analysis (Table S10A). These ranks compare signals within the cortical trace (cortex\_windows.csv).

**Figure S2.**
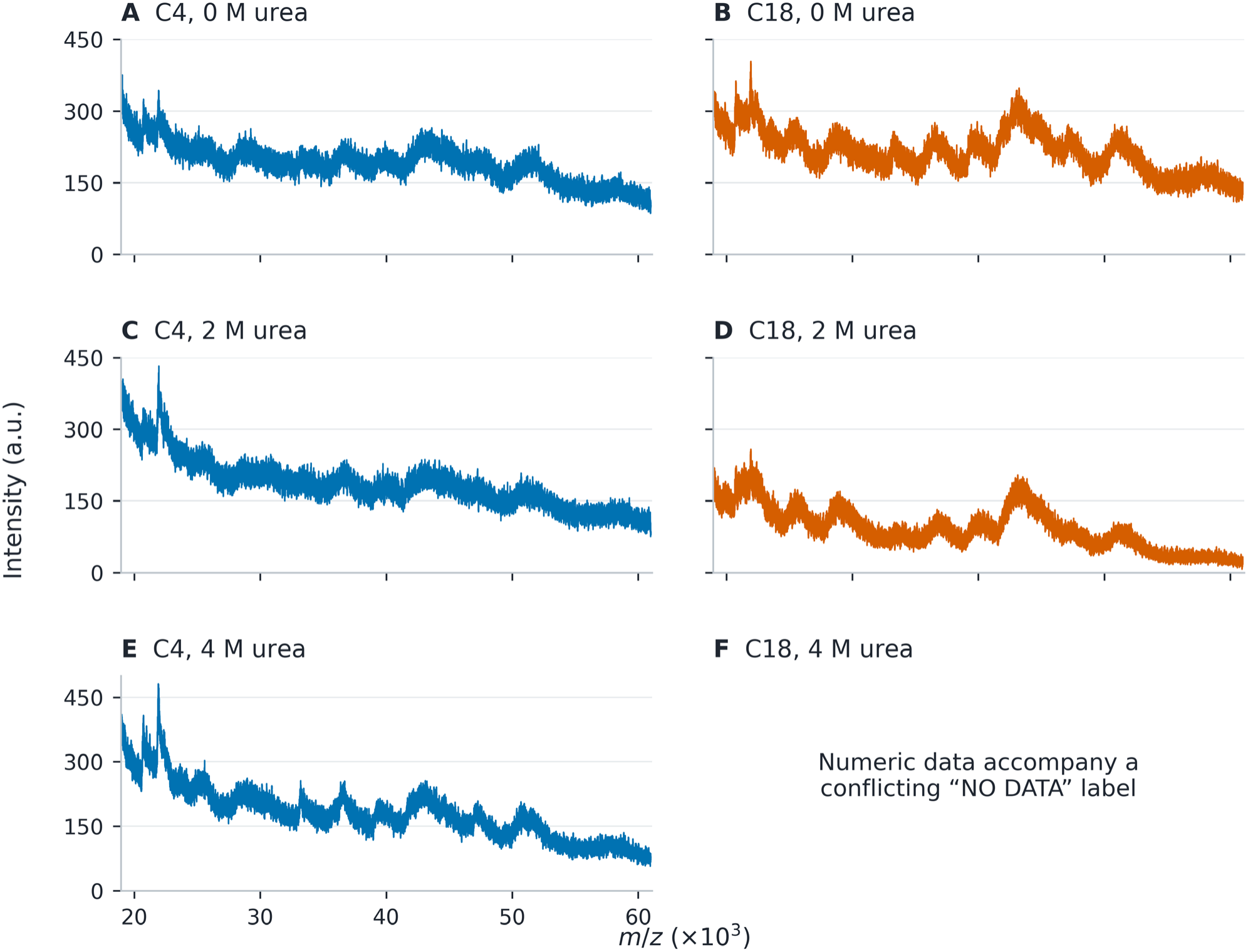
Higher-range spectra after C4 and C18 cleanup. Positive-ion linear MALDI-TOF spectra of rat brain extracts after C4 (left) or C18 (right) cleanup at **(A, B)** 0 M, **(C, D)** 2 M and **(E, F)** 4 M urea. The nominal 20–60 kDa method exported coordinates from *m/z* 18,999.932 to 60,999.262. Intensities are in arbitrary units. **(F)** We omitted the C18 trace because the graph worksheet labeled this acquisition “NO DATA” despite numerical values in the workbook (Table S1). This discrepancy is separate from the conflicting shot counts for lower-range C4 at 4 M. All panels are qualitative. The higher-range calibration check lacked a resolved standard.

**Figure S3.**
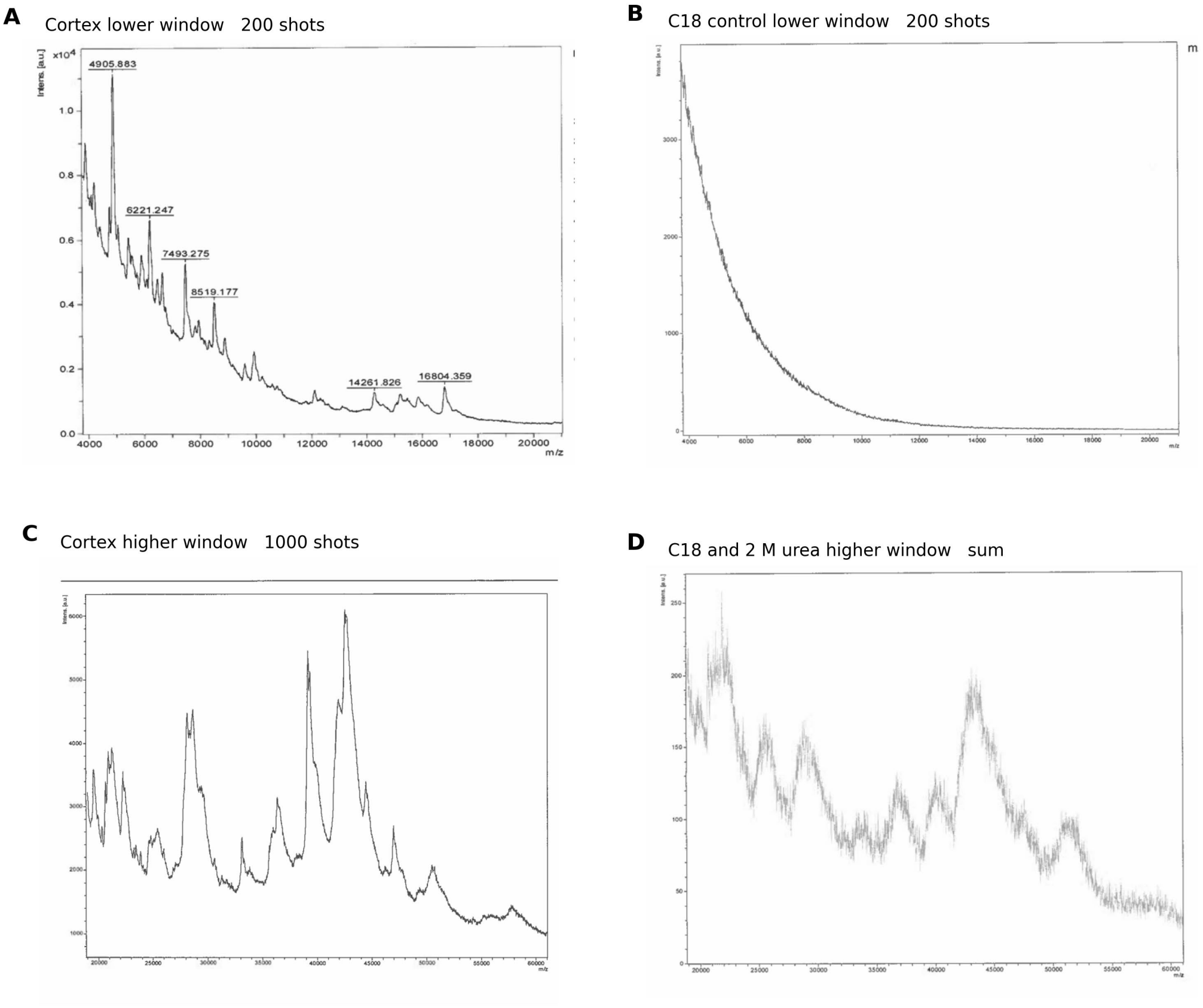
Archived cortical spectra, C18 control and preparation sum. **(A)** Lower-range rat cortex sum, 5 µL, 200 shots (record S9, p. 18). **(B)** Lower-range C18 control of unspecified composition, 200 shots (record S5, p. 1). The acquisitions were unmatched, so the control cannot supply a quantitative background for A. **(C)** Higher-range SD2 cortex, 1,000 shots (record S1, p. 4). **(D)** Higher-range sum labeled C18 and 2 M urea (record S6, p. 3). Each panel plots intensity (a.u.) against *m/z* on the original scales. The broad features near *m/z* 22,000-28,000 and 34,000-39,000 in the higher range are qualitative. Their positions are approximate.

**Table S3.** Window placement and the C18/C4 area ratio.

| **Urea (M)** | **Nominal *m/z*** | **C4 apex (*m/z*)** | **C18 apex (*m/z*)** | **Fixed ratio** | **Recentered ratio** | **Recentered ratio range** | **Recentered ratio > 1** |
|---|---|---|---|---|---|---|---|
| 0 | 4,900 | 4,922.827 | 4,909.902 | 3.315 | 4.020 | 3.342–4.778 | 27/27 |
| 0 | 5,900 | 5,921.946 | 5,914.994 | 2.452 | 2.923 | 2.447–3.308 | 27/27 |
| 0 | 7,480 | 7,477.339 | 7,480.933 | 3.542 | 3.551 | 3.143–4.134 | 27/27 |
| 0 | 8,519 | 8,508.731 | 8,517.735 | 1.762 | 1.814 | 1.657–1.911 | 27/27 |
| 0 | 9,940 | 9,934.695 | 9,952.535 | 1.653 | 1.534 | 1.435–1.698 | 27/27 |
| 0 | 15,840 | 15,828.826 | 15,863.859 | 0.854 | 0.837 | 0.698–0.915 | 0/27 |
| 2 | 4,900 | 4,915.222 | 4,913.321 | 1.162 | 2.038 | 1.134–3.177 | 27/27 |
| 2 | 5,900 | 5,915.550 | 5,919.582 | 0.820 | 0.936 | 0.822–0.952 | 0/27 |
| 2 | 7,480 | 7,473.745 | 7,494.695 | 0.785 | 0.922 | 0.865–0.945 | 0/27 |
| 2 | 8,519 | 8,517.068 | 8,530.249 | 0.997 | 1.086 | 1.067–1.194 | 27/27 |
| 2 | 9,940 | 9,925.150 | 9,949.651 | 0.639 | 0.633 | 0.591–0.679 | 0/27 |
| 2 | 15,840 | 15,837.012 | 15,869.095 | 0.351 | 0.369 | 0.357–0.391 | 0/27 |

The apex columns give the *m/z* coordinates of the largest adjusted intensities in the original windows. Fixed and recentered ratios use setting 14. The last two columns give the range of recentered C18/C4 area ratios and the count above 1 across all 27 settings.

#### Window coordinates and setting numbers

The nominal centers were *m/z* 4,900, 5,900, 7,480, 8,519, 9,940 and 15,840. Their half-widths were 40, 50, 45, 50, 60 and 85 *m/z* units, respectively. Setting 14 used these widths, 35-unit flanks and the 20th percentile.

We added the same offset (−10, 0 or +10) to all six half-widths. Within each offset, we used flanks of 25, 35 and 45 *m/z* units in turn. For each flank width we used the 10th, 20th and 50th percentiles, in that order. This gives settings 1–27 from left to right in Figure 3.

For each trace and setting, we moved each center once to its own adjusted apex (eq 7), translated both flanks by the same amount, refitted the background and integrated positive residuals. Table S7 separates the effects of moving the limits and refitting the line. The file window_coordinates.csv lists all 648 combinations of trace, window and setting.

At *m/z* 8,519 and 2 M, recentering raised the primary area ratio from 0.997 to 1.086. C18 had the larger area in every recentered setting. The two traces can have different integration limits after this shift. Their apices need not represent the same molecular species.

**Figure S4.**
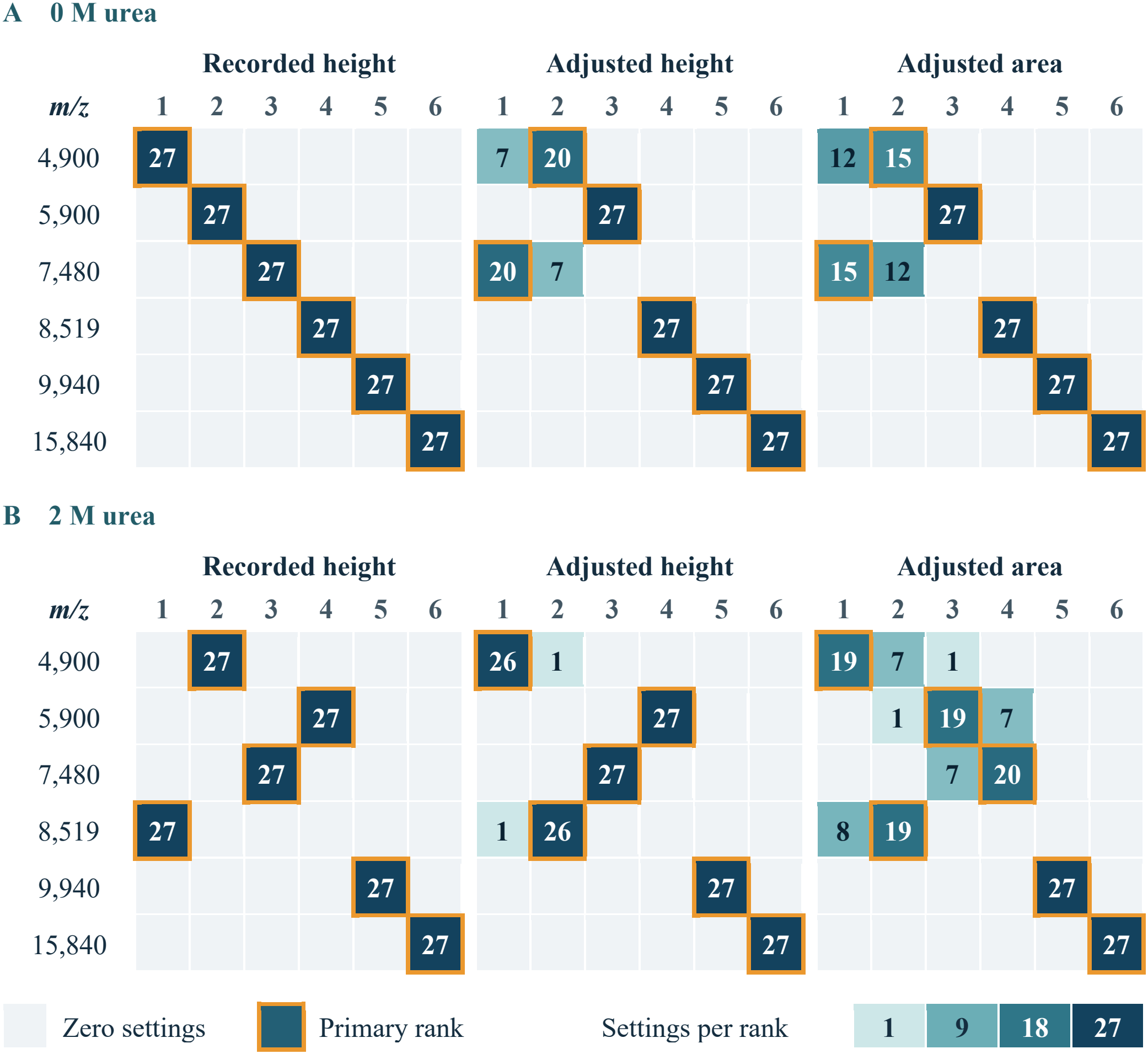
Rank frequencies of the six C18/C4 ratios. **(A)** 0 M and **(B)** 2 M urea. Rank 1 denotes the largest unrounded C18/C4 ratio, even if all six ratios are below 1. For each measure, the six counts in a row sum to 27 (eq 10). Blank cells denote zero. Darker shading indicates higher counts. Orange outlines mark setting 14 (Table 1A). Each panel uses one pair of spectra.

#### Panel B, setting 25

With a +10 offset, 45-unit flanks and the 10th percentile, *m/z* 5,900 rose from fourth to second by area. Bold identifies second place. Values in parentheses are C18/C4 ratios. This was the only replacement after integration.

| **2 M, setting 25** | **Rank 1** | **Rank 2** | **Rank 3** | **Rank 4** |
|---|---|---|---|---|
| Adjusted height | 8,519 (1.1378) | **4,900 (1.1346)** | 7,480 (0.9353) | 5,900 (0.7758) |
| Adjusted area | 8,519 (1.0188) | **5,900 (0.8847)** | 4,900 (0.8562) | 7,480 (0.7561) |

**Table S4.** Margins and effective widths when integration changed first place. In each of the 12 cases, the two leading features exchanged places and the pair remained intact. At 0 M, *m/z* 7,480 led by adjusted height and 4,900 by area. At 2 M, 4,900 led by adjusted height and 8,519 by area. IDs follow Figure 3 from left to right.

| **Processing setting** |  |  | **Adjusted height** |  |  | **Integrated area** |  |  |
| **Urea (M)** | **ID** | **Offset / flank / percentile** | **ΔE (*m/z*)** | **ΔR** | **Gap (%)** | **ΔE (*m/z*)** | **ΔR** | **Gap (%)** |
|---|---|---|---|---|---|---|---|---|
| 0 | 4 | −10 / 35 / 10 | **+3.94** | 0.1180 | 3.77 | **+6.91** | 0.2412 | 6.85 |
| 0 | 6 | −10 / 35 / 50 | **+6.25** | 0.1252 | 3.67 | **+8.54** | 0.4172 | 10.33 |
| 0 | 8 | −10 / 45 / 20 | **+4.36** | 0.1067 | 3.34 | **+6.36** | 0.1637 | 4.53 |
| 0 | 11 | 0 / 25 / 20 | **+4.27** | 0.0631 | 1.97 | **+5.77** | 0.0924 | 2.61 |
| 0 | 21 | +10 / 25 / 50 | **+4.93** | 0.1084 | 3.32 | **+6.35** | 0.0084 | 0.23 |
| 2 | 16 | 0 / 45 / 10 | **−10.72** | 0.0373 | 3.30 | **−6.92** | 0.0632 | 6.71 |
| 2 | 17 | 0 / 45 / 20 | **−10.35** | 0.0555 | 4.89 | **−6.77** | 0.0471 | 4.89 |
| 2 | 19 | +10 / 25 / 10 | **−15.12** | 0.0770 | 6.84 | **−7.00** | 0.0862 | 9.40 |
| 2 | 22 | +10 / 35 / 10 | **−17.42** | 0.0403 | 3.57 | **−6.94** | 0.1383 | 15.89 |
| 2 | 23 | +10 / 35 / 20 | **−17.19** | 0.0417 | 3.67 | **−6.63** | 0.1437 | 16.42 |
| 2 | 26 | +10 / 45 / 20 | **−16.23** | 0.0574 | 5.05 | **−6.76** | 0.1108 | 12.21 |
| 2 | 27 | +10 / 45 / 50 | **−13.53** | 0.1389 | 12.05 | **−5.92** | 0.0378 | 3.76 |

#### Margins and widths

*ΔR* = *R₁* − *R₂* and gap (%) = 100*ΔR*/*R₂*. For each leader, *ΔE* is its effective width in C18 minus that in C4 (eq 5). Offset, flank width and *ΔE* are in *m/z* units. Across the seven exchanges at 2 M, the C18 width was 19.0–25.7% smaller at *m/z* 4,900 and 9.4–11.0% smaller at 8,519 (switch_widths.csv).

#### How often did the leader or the pair change?

| **Comparison** | **0 M urea** |  | **2 M urea** |  |
| **Change in measurement** | **First** | **Top two** | **First** | **Top two** |
|---|---|---|---|---|
| Recorded height → adjusted height | 20/27 | 27/27 | 26/27 | 0/27 |
| Adjusted height → area | 5/27 | 0/27 | 7/27 | 1/27 |
| Fixed area → recentered area | 19/27 | 0/27 | 8/27 | 1/27 |

“First” counts changes in the leader. “Top two” counts replacements regardless of order. At 2 M, setting 25 changed only the second feature after integration (Figure S4B). Recentering includes refitting the background.

#### Threshold for a tie

For adjacent ratios a > b, the equal and opposite percentage changes needed to tie them are 100(a − b)/(a + b). Among the 12 exchanges, the smallest area threshold was 0.114% (0 M, setting 21). Across all 54 area rankings, it was 0.048% (0 M, setting 10). At 2 M, setting 25, the thresholds were 7.05% for first and second and 1.63% for second and third. These are sensitivity calculations (selection_thresholds.csv).

| **Measure** | **Median change ranks 1–2** | **Median change ranks 2–3** | **≤1% change ranks 1–2** | **≤1% change ranks 2–3** |
|---|---|---|---|---|
| Adjusted height | 4.71% | 12.67% | 6/54 | 0/54 |
| Adjusted area | 6.98% | 10.60% | 3/54 | 0/54 |

The final two columns count rankings in which opposing changes of at most 1% each would produce a tie.

**Table S5.** Effective widths and local signal contrast.

| **Profile and window** |  |  | **Height (a.u.)** |  | **Integrated signal** |  | **Flank estimate** |  |
| **Urea (M)** | **Nominal *m/z*** | **Tip** | **Recorded** | **Adjusted** | **Area** | **Width** | **Noise scale** | **Local S/N** |
|---|---|---|---|---|---|---|---|---|
| 0 | 4,900 | C4 | 1,205 | 275.8 | 13,117 | 47.56 | 29.11 | 9.48 |
| 0 | 4,900 | C18 | 3,420 | 857.9 | 43,489 | 50.69 | 33.43 | 25.67 |
| 0 | 5,900 | C4 | 1,287 | 332.0 | 11,786 | 35.50 | 23.95 | 13.86 |
| 0 | 5,900 | C18 | 3,019 | 685.1 | 28,905 | 42.19 | 38.43 | 17.83 |
| 0 | 7,480 | C4 | 1,587 | 536.9 | 27,758 | 51.70 | 30.48 | 17.62 |
| 0 | 7,480 | C18 | 3,685 | 1,755.0 | 98,319 | 56.02 | 38.80 | 45.23 |
| 0 | 8,519 | C4 | 2,899 | 1,754.5 | 104,541 | 59.59 | 33.45 | 52.45 |
| 0 | 8,519 | C18 | 5,210 | 2,765.5 | 184,218 | 66.61 | 62.34 | 44.36 |
| 0 | 9,940 | C4 | 1,270 | 565.2 | 38,040 | 67.31 | 17.51 | 32.28 |
| 0 | 9,940 | C18 | 2,112 | 782.5 | 62,895 | 80.37 | 20.06 | 39.00 |
| 0 | 15,840 | C4 | 1,047 | 445.0 | 39,261 | 88.22 | 14.91 | 29.84 |
| 0 | 15,840 | C18 | 1,270 | 365.4 | 33,545 | 91.80 | 12.79 | 28.57 |
| 2 | 4,900 | C4 | 551 | 132.3 | 6,470 | 48.91 | 13.67 | 9.68 |
| 2 | 4,900 | C18 | 374 | 177.1 | 7,520 | 42.47 | 5.74 | 30.88 |
| 2 | 5,900 | C4 | 567 | 129.9 | 5,011 | 38.59 | 11.78 | 11.02 |
| 2 | 5,900 | C18 | 283 | 94.7 | 4,111 | 43.40 | 4.52 | 20.98 |
| 2 | 7,480 | C4 | 606 | 239.2 | 14,216 | 59.42 | 8.05 | 29.71 |
| 2 | 7,480 | C18 | 381 | 226.7 | 11,156 | 49.21 | 5.13 | 44.17 |
| 2 | 8,519 | C4 | 1,001 | 559.7 | 34,817 | 62.21 | 12.49 | 44.82 |
| 2 | 8,519 | C18 | 860 | 628.1 | 34,704 | 55.25 | 9.28 | 67.66 |
| 2 | 9,940 | C4 | 375 | 147.5 | 9,846 | 66.75 | 4.71 | 31.30 |
| 2 | 9,940 | C18 | 175 | 88.8 | 6,290 | 70.82 | 3.08 | 28.83 |
| 2 | 15,840 | C4 | 379 | 149.0 | 13,575 | 91.11 | 5.50 | 27.08 |
| 2 | 15,840 | C18 | 128 | 67.5 | 4,770 | 70.69 | 2.50 | 26.99 |

#### Units

Setting 14 uses the primary fixed windows. Area integrates positive residuals (a.u. × *m/z*). Effective width equals area divided by adjusted height (*m/z* units). The noise scale is in a.u. and the local signal-to-noise ratio (S/N) is dimensionless. Table S4 uses the setting in each row.

#### Local S/N calculation

We fitted *a* separate least-squares line within each 35-unit flank and pooled the residuals *e* from both flanks. We divided adjusted height by 1.4826 × median(|*e* − median(*e*)|), the scaled median absolute deviation. The denominator includes local spectral structure as well as noise. Tables 2 and 3 report the instrument’s own S/N.

#### Interpretation

The median lag-one Pearson correlation of the residuals was 0.952 across 48 flanks. Adjusted height and the local proxy favored different sorbents at *m/z* 8,519 at 0 M and at 5,900 and 7,480 at 2 M. The file width_noise.csv gives flank sample counts and correlations.

**Table S6.** C18/C4 ratios under three background models.

| **Window** |  | **Recorded** | **Flank percentile** |  | **Least squares** |  | **White top-hat** |  |
| **Urea (M)** | ***m/z*** | **Height** | **Height** | **Area** | **Height** | **Area** | **Height** | **Area** |
|---|---|---|---|---|---|---|---|---|
| 0 | 4,900 | 2.838 | 3.111 | 3.315 | 3.300 | 3.760 | 2.737 | 2.613 |
| 0 | 5,900 | 2.346 | 2.063 | 2.452 | 2.096 | 2.678 | 2.194 | 2.473 |
| 0 | 7,480 | 2.322 | 3.269 | 3.542 | 3.418 | 3.858 | 3.157 | 3.301 |
| 0 | 8,519 | 1.797 | 1.576 | 1.762 | 1.558 | 1.743 | 1.682 | 1.891 |
| 0 | 9,940 | 1.663 | 1.385 | 1.653 | 1.356 | 1.611 | 1.384 | 1.513 |
| 0 | 15,840 | 1.213 | **0.821** | 0.854 | **0.820** | 0.853 | **0.845** | 0.836 |
| 2 | 4,900 | 0.679 | **1.338** | 1.162 | **1.495** | 1.513 | **1.120** | 0.905 |
| 2 | 5,900 | 0.499 | 0.729 | 0.820 | 0.737 | 0.869 | 0.770 | 0.835 |
| 2 | 7,480 | 0.629 | 0.948 | 0.785 | 0.961 | 0.796 | **1.083** | 0.938 |
| 2 | 8,519 | 0.859 | **1.122** | 0.997 | **1.118** | 0.989 | **1.126** | 0.989 |
| 2 | 9,940 | 0.467 | 0.602 | 0.639 | 0.596 | 0.628 | 0.593 | 0.588 |
| 2 | 15,840 | 0.338 | 0.453 | 0.351 | 0.449 | 0.337 | 0.511 | 0.434 |

Bold height ratios mark reversals of the recorded ordering. All methods used the same nominal limits and integrated positive residuals. Ratios above 1 favor C18. We determined reversals before rounding.

#### Background estimators and filter scale

The primary line joins the two flank 20th percentiles at their median coordinates. The alternative fits a single unweighted least-squares line to both flanks. For the white top-hat transform, we took a running minimum and then a running maximum of the minima. We subtracted this morphological opening from the original trace. Both passes used a radius of 120 *m/z* units on the native grid.

Radii of 96, 120 and 144 *m/z* units gave the same four height reversals. At 0 M, the leading area ratios were 2.981, 3.301 and 2.826 at *m/z* 4,900, 7,480 and 7,480, respectively. At 2 M, *m/z* 8,519 led at all three radii with ratios of 0.956, 0.989 and 1.014 (alt_radii.csv).

##### Implementation

We implemented the coordinate-based filter in Python. For background on the use of morphological filters in mass spectrometry, see ref 2. Table S8 tests a different filter scale defined in samples.

### Random placement of six windows (Figure 5B)

Using NumPy PCG64 (seed 20261219), we drew six independent continuous uniform centers in Table 1A order. We inset each end of *m/z* 3,800.080–20,999.916 by the corresponding half-width plus 35 units. We rejected entire sets if any windows including flanks touched or overlapped. We applied 10,000 accepted sets to all four traces with the 20th-percentile rule.

Of 120,000 comparisons, 2,727 lacked a positive adjusted maximum in one or both traces. Of the remaining 117,273, 30,359 reversed (25.9%). The 13 ties counted as nonreversals. Figure 5B and Table S9 use only the 7,987 complete sets. The file placement_sets.csv records every accepted set and outcome.

**Table S7.** Effects of moving the integration limits and refitting the background. At setting 14, we recentered each window on its adjusted apex. We first integrated with the original background line held fixed and then refitted the line using the shifted flanks. Both steps integrated positive residuals. The table reports C18/C4 area ratios.

| **Comparison** |  | **Area ratio** |  |  | **Change in ratio** |  |
| **Urea (M)** | ***m/z*** | **Fixed** | **Shifted,<br>line held** | **Shifted,<br>line refitted** | **Moving<br>limits** | **Refitting<br>line** |
|---|---|---|---|---|---|---|
| 0 | 4,900 | 3.3153 | 3.6133 | 4.0202 | +0.2979 | +0.4069 |
| 0 | 5,900 | 2.4525 | 2.5452 | 2.9234 | +0.0928 | +0.3782 |
| 0 | 7,480 | 3.5420 | 3.5454 | 3.5512 | +0.0034 | +0.0058 |
| 0 | 8,519 | 1.7622 | 1.7814 | 1.8139 | +0.0192 | +0.0326 |
| 0 | 9,940 | 1.6534 | 1.5953 | 1.5341 | −0.0581 | −0.0612 |
| 0 | 15,840 | 0.8544 | 0.8289 | 0.8372 | −0.0256 | +0.0083 |
| 2 | 4,900 | 1.1623 | 1.4135 | 2.0379 | +0.2512 | +0.6244 |
| 2 | 5,900 | 0.8203 | 0.8367 | 0.9356 | +0.0164 | +0.0989 |
| 2 | 7,480 | 0.7848 | 0.8121 | 0.9218 | +0.0274 | +0.1097 |
| 2 | 8,519 | 0.9968 | 1.0294 | 1.0858 | +0.0327 | +0.0564 |
| 2 | 9,940 | 0.6388 | 0.6439 | 0.6329 | +0.0051 | −0.0110 |
| 2 | 15,840 | 0.3513 | 0.3519 | 0.3693 | +0.0005 | +0.0174 |

#### Order of operations

Each change is relative to the preceding unrounded ratio. At 0 M, moving the limits changed the leader in four settings and refitting changed it in 17. One change reversed, leaving 19 net changes. At 2 M, the steps changed the leader in seven settings and one setting, respectively, with no overlap.

### Worked calculations for Figure 2

At *m/z* 15,840 and 0 M, the left and right 20th percentiles were 831.6 and 950.0 a.u. for C18 and 573.0 and 638.0 a.u. for C4. The apices remained at *m/z* 15,863.859 and 15,828.826, respectively. The C18 minus C4 difference in adjusted height was negative (eq 6).

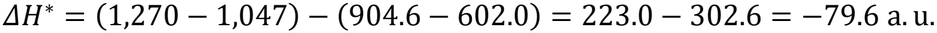

Integration over 748 coordinates per trace gave the lowest area ratio. Its separation from the largest ratio, at *m/z* 7,480, was 2.05 on the log₂ scale (eq 4).

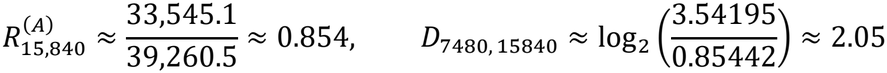

At *m/z* 8,519 and 2 M, the height and width ratios had opposing effects on the area ratio (eq 5).

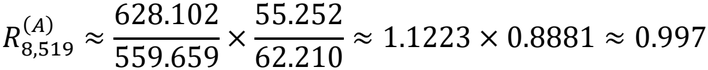

#### Apex movement

Subtraction moved five of 24 maxima. These were C18 at 0 M (*m/z* 8,519 and 9,940), C18 at 2 M (4,900) and C4 at 2 M (7,480 and 15,840). At 4,900, the C18 maximum moved from 4,918.390 to 4,913.321. The residual at the recorded apex was 175.6 a.u. and the new maximum was 177.1 a.u.

**Figure S5.**
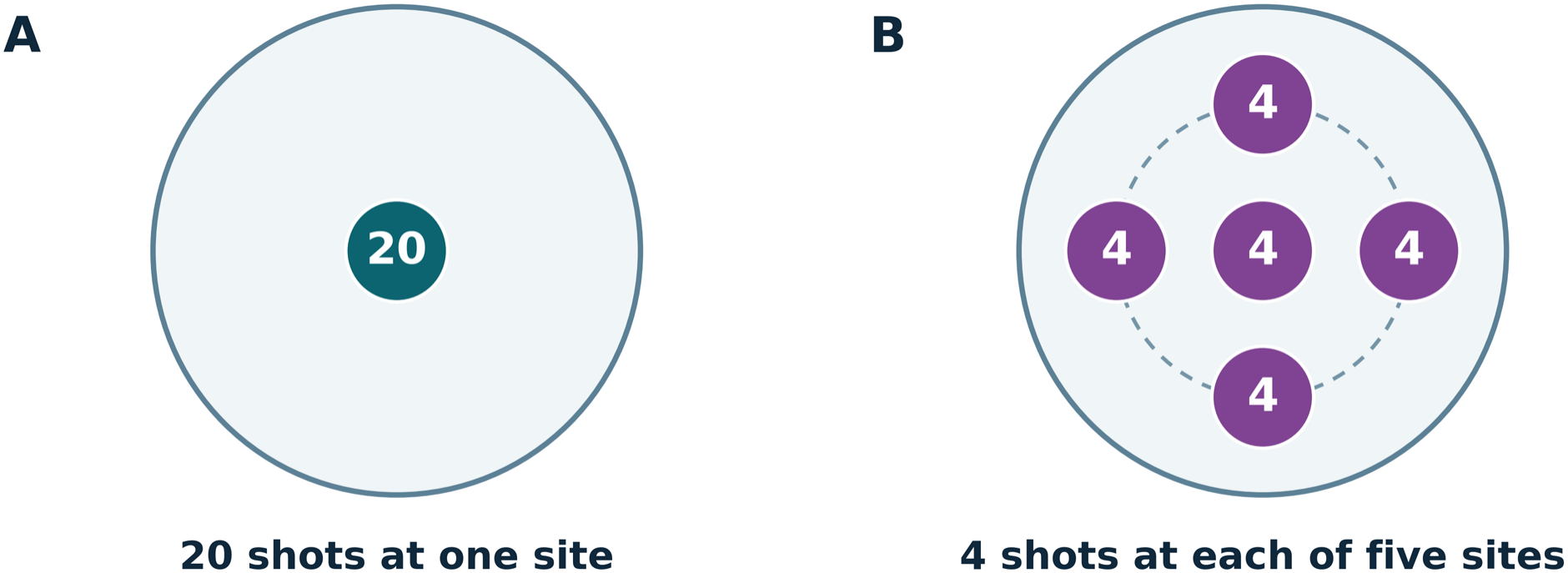
Two proposed sampling patterns for a 20-shot acquisition. Each large circle represents a single deposit on a MALDI target. Colored circles mark proposed irradiation sites. Numbers indicate shots per site. **(A)** All 20 shots target the center. **(B)** Four shots target each of five sites, one central and four equally spaced around the dashed circle. Small crystals may form away from the center, and uneven incorporation of analyte can affect ion yield. The two patterns would test spatial coverage at a fixed shot count. The archived spectra lack shot coordinates and crystal maps. Neither pattern can be assigned retrospectively to a recorded spectrum.

**Figure S6.**
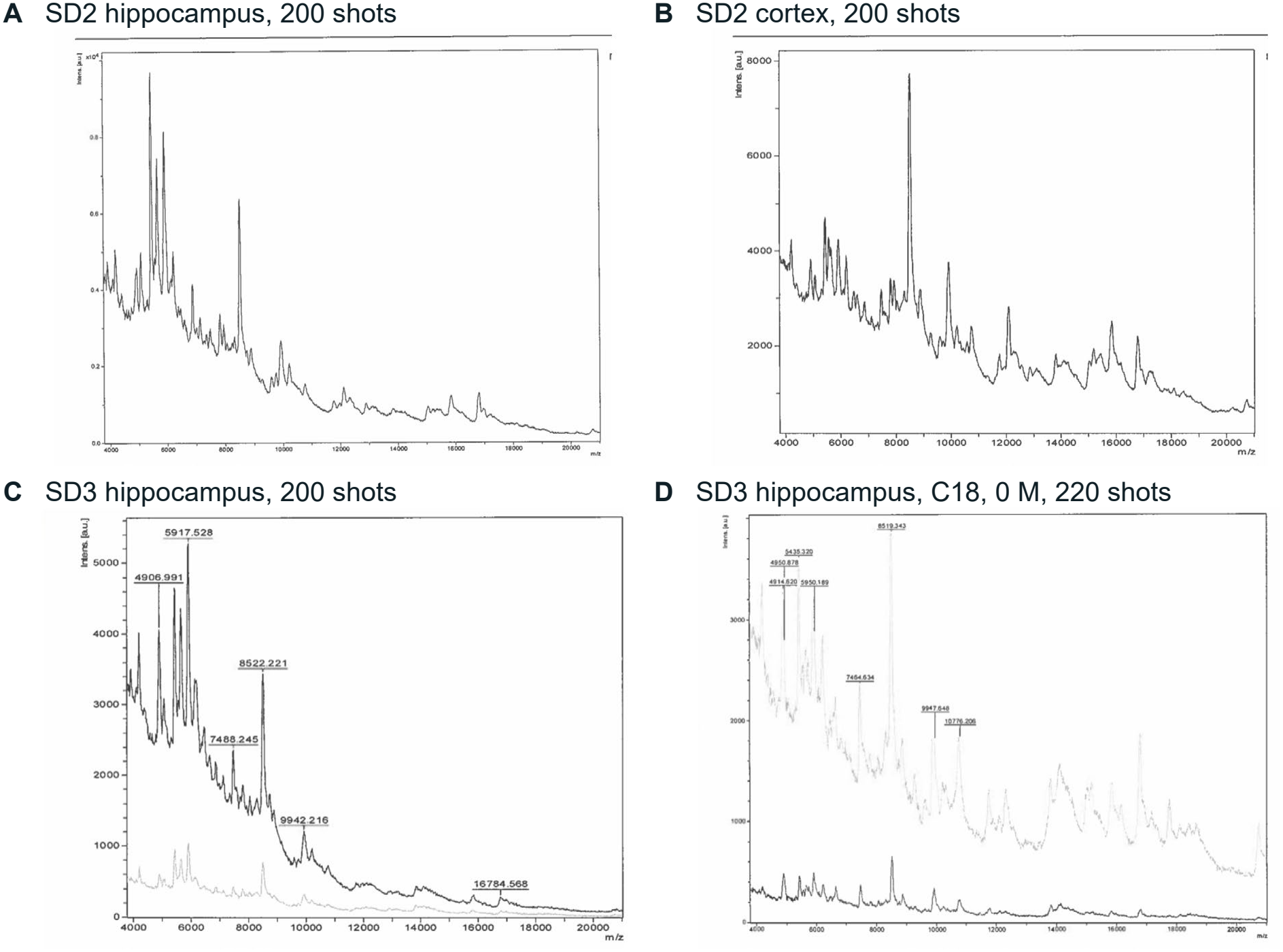
Archived hippocampal and cortical spectra. **Source spectra.** Positive-ion linear MALDI-TOF records from SD2 show hippocampus **(A)** and cortex **(B)** (record S1, pp. 8 and 10). **(C, D)** Original SD3 hippocampal overlays from records S11 and S12 (p. 1 of each). Only D is labeled C18 at 0 M urea. Read intensities within each panel because the original axes and scales differ.

#### Reading the SD3 records

Figure 6 and Table 2 use the printed peak lists. In D, the annotation at *m/z* 5,950.169 (S/N 3) refers to a peak adjacent to the selected S12 centroid at 5,919.080 (S/N 5). Both appear in the peak list. Similar positions across acquisitions cannot establish molecular identity.

The two SD3 acquisitions came from the same animal. The repeat identifier in S12 denotes a technical acquisition. These records cannot supply replicate variance for the four primary profiles in Table 1.

### Panels C and D. Selected centroids and instrument S/N

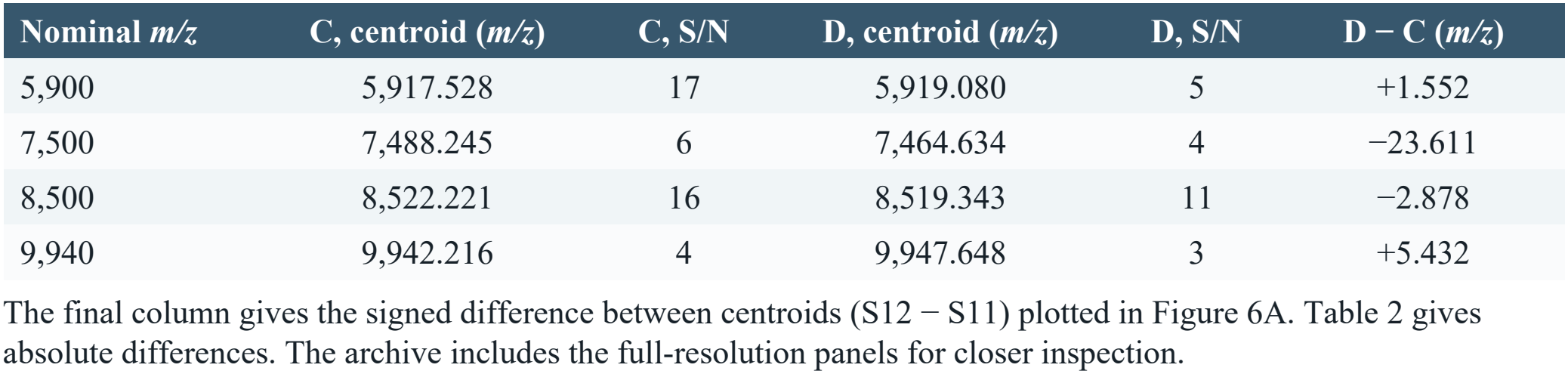

| **Nominal *m/z*** | **C, centroid (*m/z*)** | **C, S/N** | **D, centroid (*m/z*)** | **D, S/N** | **D − C (*m/z*)** |
|---|---|---|---|---|---|
| 5,900 | 5,917.528 | 17 | 5,919.080 | 5 | +1.552 |
| 7,500 | 7,488.245 | 6 | 7,464.634 | 4 | −23.611 |
| 8,500 | 8,522.221 | 16 | 8,519.343 | 11 | −2.878 |
| 9,940 | 9,942.216 | 4 | 9,947.648 | 3 | +5.432 |

The final column gives the signed difference between centroids (S12 − S11) plotted in Figure 6A. Table 2 gives absolute differences. The archive includes the full-resolution panels for closer inspection.

**Table S8.** Background filters defined in samples on the acquisition grid. We implemented two MALDIquant 1.22.3 options in Python (refs 1 and 3). Statistics-sensitive nonlinear iterative peak clipping (SNIP) is the default. TopHat is an alternative. The five response columns report C18/C4 ratios. Bold height ratios mark reversals relative to recorded height.

| **Urea (M)** | **Center (*m/z*)** | **Recorded height** | **SNIP height** | **SNIP area** | **TopHat height** | **TopHat area** |
|---|---|---|---|---|---|---|
| 0 | 4,900 | 2.838 | 2.9487 | 3.0434 | 1.1338 | 0.7910 |
| 0 | 5,900 | 2.346 | 2.0736 | 2.4052 | 1.1350 | 0.8953 |
| 0 | 7,480 | 2.322 | 3.2826 | 3.5640 | 1.6595 | 1.3337 |
| 0 | 8,519 | 1.797 | 1.5742 | 1.7887 | 1.0280 | 0.9632 |
| 0 | 9,940 | 1.663 | 1.3480 | 1.5892 | **0.9247** | 0.8444 |
| 0 | 15,840 | 1.213 | **0.8271** | 0.8618 | **0.9286** | 1.1086 |
| 2 | 4,900 | 0.679 | **1.3234** | 1.1417 | 0.8889 | 0.5828 |
| 2 | 5,900 | 0.499 | 0.7319 | 0.7899 | 0.4630 | 0.6063 |
| 2 | 7,480 | 0.629 | 0.9998 | 0.8346 | **1.4634** | 1.0622 |
| 2 | 8,519 | 0.859 | **1.1517** | 1.0247 | **1.3093** | 1.2429 |
| 2 | 9,940 | 0.467 | 0.5841 | 0.6088 | 0.5094 | 0.4670 |
| 2 | 15,840 | 0.338 | 0.4830 | 0.3952 | 0.7429 | 0.7456 |

#### Filters

At offsets decreasing from 100 samples to 1, SNIP replaced each value with the smaller of itself and the mean of its two neighbors at that offset. Each pass used the preceding pass. Points without both neighbors retained their values. TopHat applied a running minimum and then a running maximum, each with a radius of 100 samples and repeated edge values. We subtracted each estimated baseline once from the full recorded trace.

#### Scale and verification

Near *m/z* 8,519, the 100-sample and 120 *m/z*-unit top-hat radii correspond to single-pass spans of 33.36 and 240 *m/z* units. At 2 M, that feature led by area with both filters (ratios 1.243 and 0.989, respectively). The Python implementations passed four published test cases and two scalar checks. We did not run the full R workflow (Software_baselines.md).

**Table S9.** Height reversals by position of the recorded maximum. Entries give reversals/evaluable comparisons (%) in the 7,987 complete sets in Figure 5B. In each trace, a window passed the post hoc check if its recorded maximum strictly exceeded the maximum in each 35-unit flank. All 12 selected comparisons passed in both traces.

| **Recorded maxima** | **0 M urea** | **2 M urea** | **Both pairs** |
|---|---|---|---|
| Both pass | 4,452/12,994 (34.3%) | 1,067/12,487 (8.5%) | 5,519/25,481 (21.7%) |
| One or neither passes | 15,334/34,928 (43.9%) | 3,593/35,435 (10.1%) | 18,927/70,363 (26.9%) |
| All comparisons | 19,786/47,922 (41.3%) | 4,660/47,922 (9.7%) | 24,446/95,844 (25.5%) |

The 95,844 comparisons include 11 ties, counted as nonreversals. Exactly three reversals occurred in 2,340 sets (29.3%) and at least three in 5,236 (65.6%). Each set reused the same four spectra. The position criterion allows unresolved peaks.

**Table S10.** Within-spectrum rankings in four regional profiles. We used each distinct positive-ion trace once. The hippocampal worksheets labeled SD1 C1, SD2 C2 and SD3 B3 were identical across five workbook copies. The cortical sum appears in Figure S1A. Table 4 reports rankings within these four traces.

| **A. Primary measurements on the original grids** |  |  |  |  |  |  |
| **Profile** | **Center<br>(*m/z*)** | **Recorded<br>height (a.u.)** | **Adjusted<br>height (a.u.)** | **Area<br>(a.u. × *m/z*)** | **Width<br>(*m/z*)** |  |
|---|---|---|---|---|---|---|
| Hipp. SD1 | 5,900 | 3,100 | 238.0 | 4,599 | 19.32 |  |
| Hipp. SD1 | 7,480 | 3,067 | 74.6 | 109 | 1.46 |  |
| Hipp. SD1 | 8,519 | **3,548** | **1,012.7** | 61,001 | 60.24 |  |
| Hipp. SD1 | 9,940 | 2,009 | 410.1 | 26,931 | 65.66 |  |
| Hipp. SD1 | 15,840 | 2,890 | 760.3 | **63,850** | 83.98 |  |
| Hipp. SD2 | 5,900 | 2,197 | 223.9 | 938 | 4.19 |  |
| Hipp. SD2 | 7,480 | 1,957 | 254.7 | 11,492 | 45.13 |  |
| Hipp. SD2 | 8,519 | **2,599** | **1,023.0** | **58,458** | 57.14 |  |
| Hipp. SD2 | 9,940 | 1,603 | 487.0 | 33,541 | 68.88 |  |
| Hipp. SD2 | 15,840 | 1,677 | 468.2 | 42,191 | 90.11 |  |
| Hipp. SD3 | 5,900 | **1,024** | 145.7 | 3,335 | 22.88 |  |
| Hipp. SD3 | 7,480 | 811 | 141.7 | 4,469 | 31.55 |  |
| Hipp. SD3 | 8,519 | 904 | **262.7** | **16,073** | 61.19 |  |
| Hipp. SD3 | 9,940 | 461 | 74.7 | 3,314 | 44.39 |  |
| Hipp. SD3 | 15,840 | 494 | 103.8 | 5,600 | 53.95 |  |
| Cortex | 5,900 | 2,937 | 29.8 | 29 | 0.96 |  |
| Cortex | 7,480 | 4,801 | 1,629.8 | 100,454 | 61.64 |  |
| Cortex | 8,519 | **8,402** | **4,907.9** | **326,303** | 66.49 |  |
| Cortex | 9,940 | 4,030 | 2,006.7 | 159,546 | 79.51 |  |
| Cortex | 15,840 | 3,440 | 1,243.6 | 130,705 | 105.10 |  |
| **B. Settings with positive adjusted responses in all five windows** |  |  |  |  |  |  |
| **Profile** | **Eligible** | **Correction<br>First** | **Correction<br>Pair** | **Integration<br>First** | **Integration<br>Pair** |  |
| Hipp. SD1 | 22/27 | 0 | 22 | 22 | 0 |  |
| Hipp. SD2 | 27/27 | 0 | 27 | 0 | 19 |  |
| Hipp. SD3 | 27/27 | 27 | 11 | 0 | 26 |  |
| Cortex | 23/27 | 0 | 23 | 0 | 1 |  |
| **C. Area at *m/z* 15,840 divided by area at *m/z* 8,519** |  |  |  |  |  |  |
| **Flank<br>(*m/z*)** | **Percentile** | **Nominal<br>85 / 50** | **50 / 50<br>Held** | **50 / 50<br>Refit** | **85 / 85<br>Held** | **85 / 85<br>Refit** |
| 25 | 10 | **1.134** | 0.914 | 0.715 | **1.043** | **1.037** |
| 25 | 20 | **1.100** | 0.899 | 0.711 | **1.021** | **1.013** |
| 25 | 50 | **1.111** | 0.924 | 0.618 | **1.070** | 0.980 |
| 35 | 10 | **1.041** | 0.847 | 0.749 | 0.942 | 0.923 |
| 35 | 20 | **1.047** | 0.862 | 0.733 | 0.969 | 0.947 |
| 35 | 50 | **1.096** | 0.913 | 0.740 | **1.058** | 0.986 |
| 45 | 10 | **1.006** | 0.814 | 0.764 | 0.886 | 0.889 |
| 45 | 20 | **1.017** | 0.836 | 0.792 | 0.926 | 0.883 |
| 45 | 50 | **1.084** | 0.904 | 0.768 | **1.044** | 0.990 |

Bold marks the largest recorded height, adjusted height and area per trace at setting 14. Width is area divided by adjusted height. SD3 began at *m/z* 5,200.124, so all four traces share five windows. Adding 4,900 in cortex preserved the leading pair for each measure at setting 14.
“First” counts changes of leader and “Pair” counts replacements. Table 4 ranks positive signals for each measure. Requiring all five adjusted maxima to be positive excluded settings 3, 6, 9, 24 and 27 in SD1 (*m/z* 7,480) and 6, 9, 12 and 15 in cortex (5,900).
**Source.** Hippocampus Data-05-20-B3(1)(1).xlsx supplied 79,837, 79,837 and 76,706 points for SD1, SD2 and SD3. Independence from records S1-S12 and the primary spectra is unverified.
In SD1, *m/z* 8,519 led by adjusted height and 15,840 led by area in all 27 settings. The 15,840 window extended 35 *m/z* units farther on either side. To isolate the effect of unequal limits, we applied each nominal half-width in turn to both signals in this spectrum.
We crossed three flank widths with three percentiles at zero offset. Nominal half-widths were 85 at *m/z* 15,840 and 50 at 8,519. At each common width, we first integrated positive residuals with the original background lines held fixed. We then moved the flanks to the new limits, refitted each line and integrated again.
Bold ratios above 1 favor *m/z* 15,840. Ratios below 1 favor *m/z* 8,519. Column headings give the two half-widths in numerator and denominator order. Both signals came from SD1. These ratios compare windows within one spectrum.

### How the integration limits affected the result

With 35-unit flanks and the 20th percentile, the nominal area ratio was 1.047. Using a common half-width of 50 reduced the ratio to 0.862 before refitting and 0.733 afterward. At a common half-width of 85, the corresponding ratios were 0.969 and 0.947. Changing the limits alone reversed the order at both widths.

After refitting, the larger area occurred at *m/z* 8,519 in all nine comparisons at half-width 50 and seven of nine at 85. The original 27 settings preserved the difference between the two widths. The equal-width control removed it. Neither choice guarantees complete integration of a single species.

#### Hippocampal workbook coordinates

The positive-ion worksheets and cells were “POS SD1 C1 5-20 (2)” A2:B79838, “POS SD2 C2 5-20” N4:O79840 and “POS SD3 B3 5-20” M4:N76709. The additional SD1 peak list supplied no separate profile. We did not infer shot counts or matrix assignments. Table S1 identifies the cortical sum.

**Table S11.** Rat protein models and sensitivity to charge state. We retrospectively selected eight UniProtKB entries covering small proteins relevant to brain profiling, globin chains and myelin basic protein (MBP) (refs 4 and 5). The 13 models test whether a specified ion could fall inside a window. We had no sequence-specific fragments or orthogonal intact mass measurements for these spectra.

| **Modeled protein** | **UniProt** | **Residues** | **Ac** | **[M + H]<sup>+</sup>** | **[M + 2H]<sup>2+</sup>** | **Window (*m/z*)** |
|---|---|---|---|---|---|---|
| Thymosin β10 | P63312 | 2–44 | 1 | 4,937.47 | 2,469.24 | **4,900** |
| Thymosin β4 | P62329 | 2–44 | 1 | 4,964.45 | 2,482.73 | — |
| Neurogranin | Q04940 | 1–78 | 0 | 7,497.26 | 3,749.13 | **7,480** |
| Neurogranin | Q04940 | 1–78 | 1 | 7,539.29 | 3,770.15 | — |
| Ubiquitin | P0CG51 | 1–76 | 0 | 8,565.74 | 4,283.38 | **8,519** |
| Acyl-CoA-binding protein | P11030 | 2–87 | 1 | 9,939.19 | 4,970.10 | **9,940** |
| Apo α-globin | P01946 | 2–142 | 0 | 15,198.17 | 7,599.59 | — |
| Apo β1-globin | P02091 | 2–147 | 0 | 15,849.01 | 7,925.01 | **15,840** |
| MBP 1 | P02688-1 | 2–195 | 1 | 21,413.80 | 10,707.41 | — |
| MBP 2 | P02688-2 | 2–59, 86–195 | 1 | 18,399.27 | 9,200.14 | — |
| MBP 3 | P02688-3 | 2–140, 182–195 | 1 | 17,137.08 | 8,569.04 | — |
| MBP 4 | P02688-4 | 2–59, 86–140, 182–195 | 1 | 14,122.55 | 7,061.78 | — |
| MBP 5 | P02688-5 | 2–59, 86–129, 141–195 | 1 | 17,151.86 | 8,576.44 | — |

Residue numbers are inclusive canonical positions. Commas join retained segments. Ac counts acetyl groups. Bold gives the nominal center of the window containing the singly protonated ion. A dash denotes no match. Extra digits allow checks at the boundaries and do not imply instrumental accuracy.

#### Mass calculation and interpretation

We summed average residue masses (ref 6), added water (18.01528 Da) and included 42.0367 Da per acetyl group (Unimod accession 1). For neutral mass M and charge *z*, the calculated *m/z* was (M + *z* × 1.007276)/*z*. We assumed reduced chains without heme or adducts, one free 76-residue ubiquitin unit and acetylated MBP chains lacking the initiator methionine.

##### Charge and window limits

No doubly protonated model fell inside a nominal window. The calculated MBP 3 ion at *m/z* 8,569.044 exceeded the upper limit of 8,569 by 0.044. Increasing the half-width by 10 admitted MBP 3 and MBP 5. The nominal integration limits cannot exclude related forms or fragments.

##### Window and apex comparisons

Five singly protonated models fell within nominal windows. Only acetylated acyl-CoA-binding protein and apo β1-globin fell within the corresponding ranges of four adjusted apices (Table 5). Acetylation moved the neurogranin model above 7,525. Narrowing the half-widths by 10 excluded ubiquitin and acetylated thymosin β10.

##### Sources

The archive supplies eight sequences, model definitions and source links in package/data/. We obtained P11030 through dbPTM. For both charge states, the analysis tested 13 forms at six centers and three widths and calculated distances to the four primary apices in each window.

### Reproducing the analysis

Extract the accompanying archive into a writable directory and preserve an unmodified copy. Run the commands below from the directory containing run_all.py. The analysis used Python 3.12.16, NumPy 2.3.5 and Matplotlib 3.10.8.

| **Step** | **Command** |
|---|---|
| Verify files before regeneration<sup>1</sup> | sha256sum -c SHA256SUMS |
| Install the specified dependencies | python -m pip install -r requirements.txt |
| Recompute results and redraw figures | python run_all.py |
| Check rankings independently | python audit_shortlists.py |

<sup>1</sup> On macOS, use shasum -a 256 -c SHA256SUMS. Regeneration replaces the output files. File bytes may differ across systems. For a numerical check that leaves files unchanged, run python package/code/verify.py.

#### How to trace a reported value

##### Inputs

The file package/data/spectra.csv contains the six lower-range spectra exported from the workbook (Table S1). The primary comparisons used the four C4 and C18 spectra at 0 and 2 M urea. We evaluated each 4 M spectrum qualitatively. Figures 6 and 7 use the instrument values transcribed in Tables 2 and 3, respectively.

##### Numerical checks

The launcher recreates 36 CSV files in package/results/ and checks all 180 data cells of Table 1 against a separate transcription. The independent check ranks the unrounded ratios in comparisons.csv and verifies all 216 counts in Figure S4, the outcomes on page S-1 and the median thresholds in Table S4. The README maps each result to its source file.

##### Figures

The launcher draws Figures 1–7 and S5. Figures S1–S3 and S6 preserve workbook plots or archived records. Figure S4 displays counts from rank_counts.csv and the setting 25 ratios from comparisons.csv. The supporting/ directory includes full-resolution copies of the plots in Figures S1–S3 and S6. Enlarge them to inspect the original annotations.

##### References

References 1, 4 and 5 below correspond to references 12, 13 and 14 in the main article, respectively.

